# Atypical B cells in human tissues share a core transcriptional programme but differ in marker expression

**DOI:** 10.64898/2026.12.01.770474

**Authors:** Alan-Dine Courey-Ghaouzi, Mattias N. E. Forsell, Christopher Sundling

**Affiliations:** Division of Infectious Diseases, Department of Medicine Solna, Karolinska Institutet, Stockholm, Sweden; Center for Molecular Medicine, Karolinska University Hospital, Stockholm, Sweden; Department of Infectious Diseases, Karolinska University Hospital, Stockholm, Sweden; Department of Clinical Microbiology, Umeå University, Umeå, Sweden

**Keywords:** atypical B cells, tissue memory B cells, single-cell transcriptomics, B cell receptor repertoire, spectral flow cytometry, FCRL4, FCRL5

## Abstract

Atypical B cells (ABCs) expand during chronic infection, autoimmune disease and ageing. They have been characterised primarily in blood, and whether ABC-like populations in human tissues share the same transcriptional programme remains unclear. We used the ABC cluster from Tabula Sapiens, a multi-organ single-cell atlas that includes blood, as our reference population, termed Systemic ABCs. We compared gene expression relative to memory B cells between Systemic ABCs and independently annotated B cell populations from tonsil, appendix and lung. In each tissue, we identified a population, termed Barrier ABCs, whose gene expression changes correlated with those of the systemic reference and their counterparts in the other tissues. A second appendix population, termed Partial ABCs, showed weaker correlations. *ITGAX*, *FCRL5*, *FGR*, *ZEB2*, *ZBTB32* and *NKG7* were consistently upregulated in Systemic and Barrier ABCs, although fold changes in the latter were approximately half to two thirds of those in the former. Compared with Systemic ABCs, Barrier ABCs showed less frequent *TBX21* detection, higher *FCRL4* expression, lower expression of *CCR7* and *CXCR4*, and increased expression of inhibitory receptor genes. *CR2* downregulation was restricted to systemic and tonsillar populations. Clonal sharing between Barrier and Partial ABCs in the appendix exceeded that expected by chance, indicating that distinct ABC phenotypes can occur within the same B cell lineage. Combining two conserved markers, CD11c and NKG7, identified B cells with ABC-associated protein features in blood, tonsil and spleen, while capturing tissue-dependent phenotypic differences, particularly in FcRL4 expression. Together, our findings identify a conserved transcriptional programme underlying phenotypically diverse ABC populations across human tissues and provide a basis for robust systematic identification beyond conventional markers established in blood.

## Introduction

Human atypical B cells (ABCs) have been studied most extensively in chronic infection and autoimmunity, where they are commonly identified by combinations of CD11c, T-bet and inhibitory receptor expression together with low CD21 (Moir et al., 2008; Weiss et al., 2009; Jenks et al., 2018). They were termed atypical because they differ from conventional memory B cells in having low CD27 and CD21 expression, increased expression of inhibitory receptors and reduced responsiveness to stimulation in vitro (Moir et al., 2008; Weiss et al., 2009; Portugal et al., 2015). Cells with a similar phenotype also arise after vaccination (Sutton et al., 2021; Steuten et al., 2023). Related populations, termed age-associated B cells, accumulate in aged mice (Hao et al., 2011; Rubtsov et al., 2011; Cancro, 2020). Comparative transcriptional analyses identified a shared ABC programme across malaria, HIV infection and systemic lupus erythematosus, indicating that the ABC phenotype is not confined to a single disease-specific response (Holla et al., 2021). ABCs nevertheless do not respond uniformly to stimulation. Malaria-associated ABCs showed attenuated B cell receptor (BCR) signalling in one experimental setting (Portugal et al., 2015), whereas other work found increased costimulatory molecule expression during infection and antibody secretion with T follicular helper cell support (Hopp et al., 2022). Multimodal analysis subsequently resolved ABC subsets with different capacities for antibody production that were associated with stages of differentiation (Reyes et al., 2023; Courey-Ghaouzi et al., 2026). Most of these studies examined circulating cells in disease, and how the shared ABC programme relates to ABC phenotypes in tissues and at steady state remains unclear.

Studies of human tissues have expanded the range of B cell populations assigned an ABC-like phenotype (Gao & Cockburn, 2022). B cells expressing FCRL4, lie beneath and within the epithelium of tonsil and Peyer’s patches (Falini et al., 2003) and form a tissue-based memory population (Ehrhardt et al., 2005) whose transcriptome differs from that of FCRL4− memory B cells (Ehrhardt et al., 2008). FCRL4 and FCRL5 have since been used to define ABC populations in tonsil (Li et al., 2020). Analyses of organs from healthy donors have identified memory B cell phenotypes and gene expression profiles that differ among blood, spleen and gut (Weisel et al., 2020). Multi-tissue surveys have further reported a CD11c+ memory population among B cells from four lymphoid tissues (Glass et al., 2020), a memory B cell subset expressing *ITGAX* and *TBX21* that resembles ABCs in an atlas of 16 tissues (Domínguez Conde et al., 2022), and an atypical memory B cell cluster enriched in blood, liver and lung in an atlas of ten tissues (de Campos-Mata et al., 2026). ABC populations comparable to those of blood also occur in the tonsils of healthy donors (Courey-Ghaouzi et al., 2026). Within gut-associated lymphoid tissue, double-negative 2 (DN2) B cells have been localised to the subepithelial dome (Montorsi et al., 2024), a site of antigen sampling, and implicated in local immunomodulatory interactions (Pitcher et al., 2026). These findings suggest that cells with ABC-like features occur in tissues under physiological conditions.

Cells with ABC features have also been characterised in inflamed tissues. In rheumatoid arthritis, B cells producing receptor activator of nuclear factor κB ligand (RANKL) in the synovium belong to a subset defined by FcRL4 (Yeo et al., 2015; Amara et al., 2017), most B cells in synovial fluid have low or absent CD21 (Thorarinsdottir et al., 2019), and the antigen-presentation gene signature of circulating T-bet+ CD11c+ memory B cells is also found in their synovial counterparts (McGrath et al., 2024). In primary Sjögren’s syndrome, FcRL4+ B cells are closely associated with the ductal epithelium of the salivary glands (Haacke et al., 2017) and express more *ITGAX* and *TBX21* than FcRL4− B cells sorted from the same parotid glands (Verstappen et al., 2020). T-bet expression itself depends on anatomical site: in healthy individuals, B cells with high T-bet are restricted to spleen, blood and bone marrow, whereas those with low T-bet recirculate through all lymphoid tissues (Johnson et al., 2020). Circulating CD21-low B cells have also been described as resembling tissue-homing cells (Rakhmanov et al., 2009), and ABCs expand locally in the salivary glands in Sjögren disease (Nishida et al., 2026). Whether the CD21− or CD21-low B cells that expand in different conditions are equivalent populations with the same gene signature remains an open question (Gjertsson et al., 2022). Each of these studies defined its populations within a single atlas, tissue or disease. It remains unclear how closely populations annotated as ABC-like in separate organs correspond to one another in their gene expression changes relative to local memory B cells, particularly as these populations were defined in separate studies using different assays and marker sets.

Three questions follow from these observations. First, it is not known whether tissue populations annotated as ABC-like share a common transcriptional programme with ABCs defined elsewhere, or only individual markers such as CD11c or FCRL5. Second, tissue ABCs could retain the canonical markers and transcriptional signature of blood ABCs while differing in functional programmes such as antigen presentation or inhibitory signalling. In that case, findings from blood ABCs would not necessarily apply to tissue ABCs. Third, distinct ABC-like phenotypes can coexist within one tissue. They may share parts of the ABC programme, but their clonal relationship cannot be inferred from gene expression alone. We therefore asked which ABC-associated expression changes recur across organs, how those changes relate to other transcriptional programmes in blood and tissue, and whether distinct local ABC phenotypes occur within the same B cell clones.

To address these questions, we analysed four single-cell datasets: the multi-organ Tabula Sapiens atlas, used as a reference, and a tonsil atlas, a healthy appendix dataset generated by cellular indexing of transcriptomes and epitopes by sequencing (CITE-seq) and the Human Lung Cell Atlas, in each of which B cell populations were annotated independently. We estimated ABC-versus-memory expression changes within each dataset and then compared these gene-level effects and the correspondence of the annotated populations across tissues.

Within Tabula Sapiens, we also examined how the ABC programme and associated immune-response gene modules vary between blood and tissue. Appendix immunoglobulin repertoires provided a test of clonal relationships between local phenotypes, and a reanalysis of published spectral flow cytometry of paired blood and tonsil samples with the inclusion of new spleen samples provided a separate comparison at the protein level. By identifying which features of the ABC programme recur across organs and which vary locally, this work provides a basis for recognising ABCs in tissues and for interpreting their local phenotypes.

## Results

### ABC populations are identified across four human tissue datasets

We examined B cells from Tabula Sapiens (Quake & The Tabula Sapiens Consortium, 2024), a tonsil atlas (Massoni-Badosa et al., 2024), a CITE-seq dataset of healthy appendix, a gut-associated lymphoid tissue (Pitcher et al., 2026), and the Human Lung Cell Atlas (Sikkema et al., 2023) (Fig. 1A,C). After quality control, the Tabula Sapiens B cell dataset comprised 100,810 cells from 16 donors and 26 tissues. The atlas sampled blood, lymphoid organs and mucosal, glandular, muscle and adipose tissues, and a donor could contribute several of them. We used its ABC cluster as the reference because Tabula Sapiens was the only one of the four datasets that included blood, where ABCs have been characterised most extensively. The tonsil analysis included 17 donors and the appendix analysis three donors. The lung atlas pooled samples from 34 studies and 353 donors and included healthy donors and patient samples. In each dataset, the memory B cell clusters were pooled and served as the comparator for subsequent expression analyses. The pooled clusters were clusters 1–3 in Tabula Sapiens, csMBC and ncsMBC (class-switched and non-class-switched memory B cells) in tonsil, ten clusters in appendix (listed in Methods) and clusters 2, 8 and 11 in lung (Supplementary Fig. 2). In tonsil, the FCRL4/5+ memory clusters were analysed as Barrier ABC, and the MBC FCRL5+ and Early MBC clusters were left out of the comparison. Using a comparator from the same dataset allowed us to compare ABC-versus-memory changes, measured as differential gene expression, across datasets without comparing raw expression levels between platforms.

**Figure 1.**
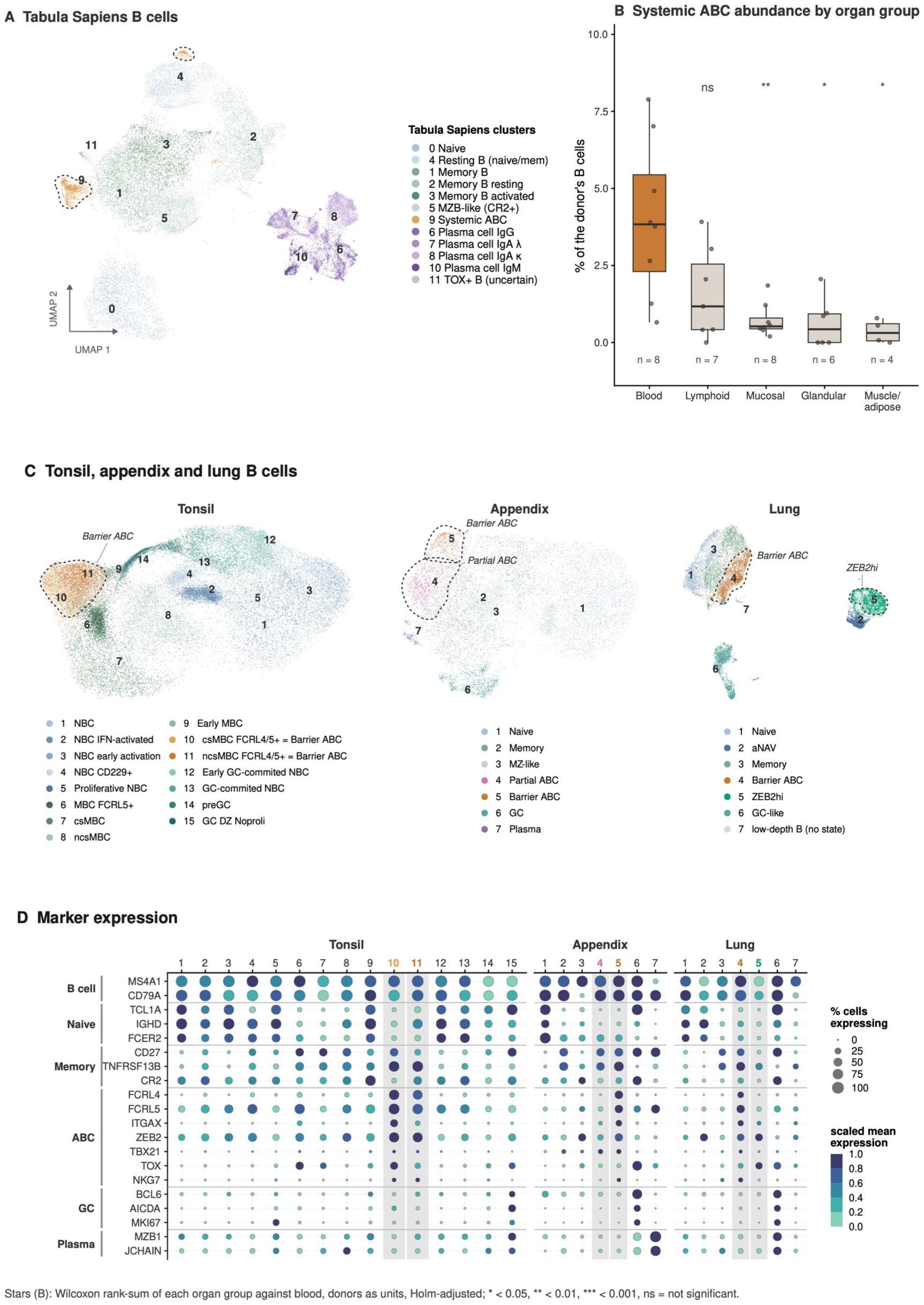
ABC populations in four human datasets. (A) UMAP of 100,810 Tabula Sapiens B cells coloured by the twelve-cluster annotation used throughout this study. Cluster 9 is labelled Systemic ABC; this cluster includes cells from several organ groups. (B) Cluster 9 as a percentage of B cells in each donor and organ group, restricted to groups with at least 50 ABCs per donor. Points are donors (blood, n = 8; lymphoid, n = 7; mucosal, n = 8; glandular, n = 6; muscle or adipose, n = 4); boxes show medians and interquartile ranges. Blood was compared with each other displayed group using unpaired Wilcoxon rank-sum tests with Holm correction, although a donor can contribute to more than one organ group; ns, adjusted P ≥ 0.05; *P < 0.05; **P < 0.01. (C) Separate embeddings of tonsil, appendix and lung B cells, shown with each dataset’s own annotation. For appendix and lung, the numbers are those of the annotated groups displayed, not of the clusters listed in Methods. In the lung panel, group 7 (grey) denotes B cells with few detected genes that were assigned to no state and excluded from all comparisons. (D) Marker expression in those three datasets. Dot size is the percentage of cells with a detected transcript; colour is mean expression scaled separately within each tissue and gene. The displayed clusters are defined within their source datasets; markers for the Tabula Sapiens clusters are shown in Supplementary Fig. 1. Dashed outlines in A and C enclose 90% of the cells of each outlined state (Systemic ABC, Barrier ABC, appendix Partial ABC and lung ZEB2hi; two-dimensional density contour; pieces holding less than 8% of the state are not drawn). Tonsil Barrier ABC comprises the csMBC FCRL4/5+ and ncsMBC FCRL4/5+ clusters. The Barrier ABC, Partial ABC and ZEB2hi columns are shaded in D. aNAV, activated naive B cells.

The Tabula Sapiens embedding contained an ABC cluster (cluster 9; 1,556 cells) adjacent to memory B cells (Fig. 1A). Its marker expression is shown alongside that of the other 11 clusters in Supplementary Fig. 1. The cluster was characterised by expression of *ITGAX*, *FCRL5*, *TBX21* and ZEB2. As a proportion of B cells, it was most frequent in blood: significantly more so than in mucosal, glandular and muscle or adipose samples (Holm-adjusted P = 0.0075, 0.022 and 0.022, respectively), but not than in lymphoid samples (P = 0.054; unpaired donor comparisons; Fig. 1B). Blood and lymphoid tissues together supplied 92% of the ABCs in the comparison with memory B cells described below (approximately 83% from lymphoid tissues and 8% from blood), and we therefore named this cluster Systemic ABC. The name denotes its origin in blood and lymphoid organs and does not imply that the cells necessarily circulate as most came from lymphoid tissue.

The tonsil, appendix and lung constitute barrier tissues and datasets from each contained a population that we annotated as Barrier ABC on the basis of *FCRL4*, *FCRL5* and *ITGAX* expression in its cluster-level profile (Fig. 1C,D): 14,807 cells in tonsil, 417 in appendix and 3,697 in lung, against 66,908, 6,909 and 12,415 memory B cells, respectively (Supplementary Fig. 2B). In tonsil, Barrier ABC corresponds to the class-switched and non-class-switched FCRL4/5+ memory B cell populations of the original atlas, which the authors describe as typical of tonsil and absent from blood and bone marrow (Massoni-Badosa et al., 2024). The appendix also contained a CD11c+, FCRL4− cluster, here called Partial ABC (932 cells), and the lung contained a cluster with high *ZEB2* expression, here called ZEB2hi (6,585 cells). The lung atlas itself does not separate B cell subtypes, so the lung populations were defined in this study (Methods). One further lung cluster consisted of B cells with few detected genes per cell (median 346, against 923 in lung memory B cells) and without ABC features. This cluster was assigned to no state and excluded from all comparisons (Fig. 1C and Methods). In the appendix, Barrier ABC had markers overlapping with DN2 B cells described in the original study, whereas Partial ABC had no clear counterpart and was closest to its class-switched memory B cells (Pitcher et al., 2026). These names are used as working labels within each dataset and not as established cell types. Whether the populations correspond across datasets is assessed below. The number of cells per donor varied considerably, especially in the lung, where only 43 of the 182 donors with Barrier ABCs contributed at least 20 cells per donor. In contrast, all 17 tonsil donors and all three appendix donors contributed cells to each naive, memory and ABC population analysed (Supplementary Fig. 2).

### Barrier ABC populations share the Systemic ABC programme, with smaller effect sizes

We first asked which tissue populations shared the ABC programme of the atlas. As the reference, we compared Systemic ABC cells with memory B cells in Tabula Sapiens by pseudobulk differential expression analysis (Methods). The resulting differential gene expression signature was called the atlas ABC programme (Supplementary Fig. 3). The comparison included the nine donors who had at least ten cells of each population (1,541 Systemic ABC and 50,416 memory B cells in total). Two of these donors contributed 61% of the Systemic ABC cells, but each donor entered the analysis as one pseudobulk profile per population, which limits the weight of these two donors. *ITGAX*, *FCRL5*, *TBX21*, *ZEB2*, *FGR*, *SOX5* and *ZBTB32* were among the 1,273 upregulated differentially expressed genes (DEGs), and *CR2* among the 1,372 downregulated DEGs (adjusted P < 0.05 and absolute log2 fold change > 0.5; Supplementary Fig. 3A–C). For each tissue population, we computed the log2 fold change of each gene relative to memory B cells of the same dataset, also by pseudobulk analysis, and correlated these values with the atlas values across all shared genes, to understand if ABC clusters shared transcriptional programmes (Fig. 2A). The Barrier ABC differential expression profiles correlated with the atlas profile in tonsil (Spearman rho = 0.39), appendix (0.37) and lung (0.47; Fig. 2B). Appendix Partial ABC correlated less (0.15), and lung ZEB2hi did not correlate (0.00), although the ZEB2hi profile is difficult to interpret because 86% of these cells came from a single study that lacked annotated memory B cells, as shown below. To test whether the higher correlation of Barrier ABC was robust, we estimated the uncertainty of each correlation by recomputing with 400 bootstrap resamplings of the genes (Fig. 2B). In this panel, each point is the correlation with the atlas (0.47, 0.39 and 0.37 for lung, tonsil and appendix Barrier ABC, 0.15 for Partial ABC and 0.00 for ZEB2hi), and each bar is the range within which the correlation fell across the resamples. The correlations showed small variation across resampling in all populations, indicating that the higher correlation of Barrier ABC with the atlas was robust to the set of genes analysed.

**Figure 2.**
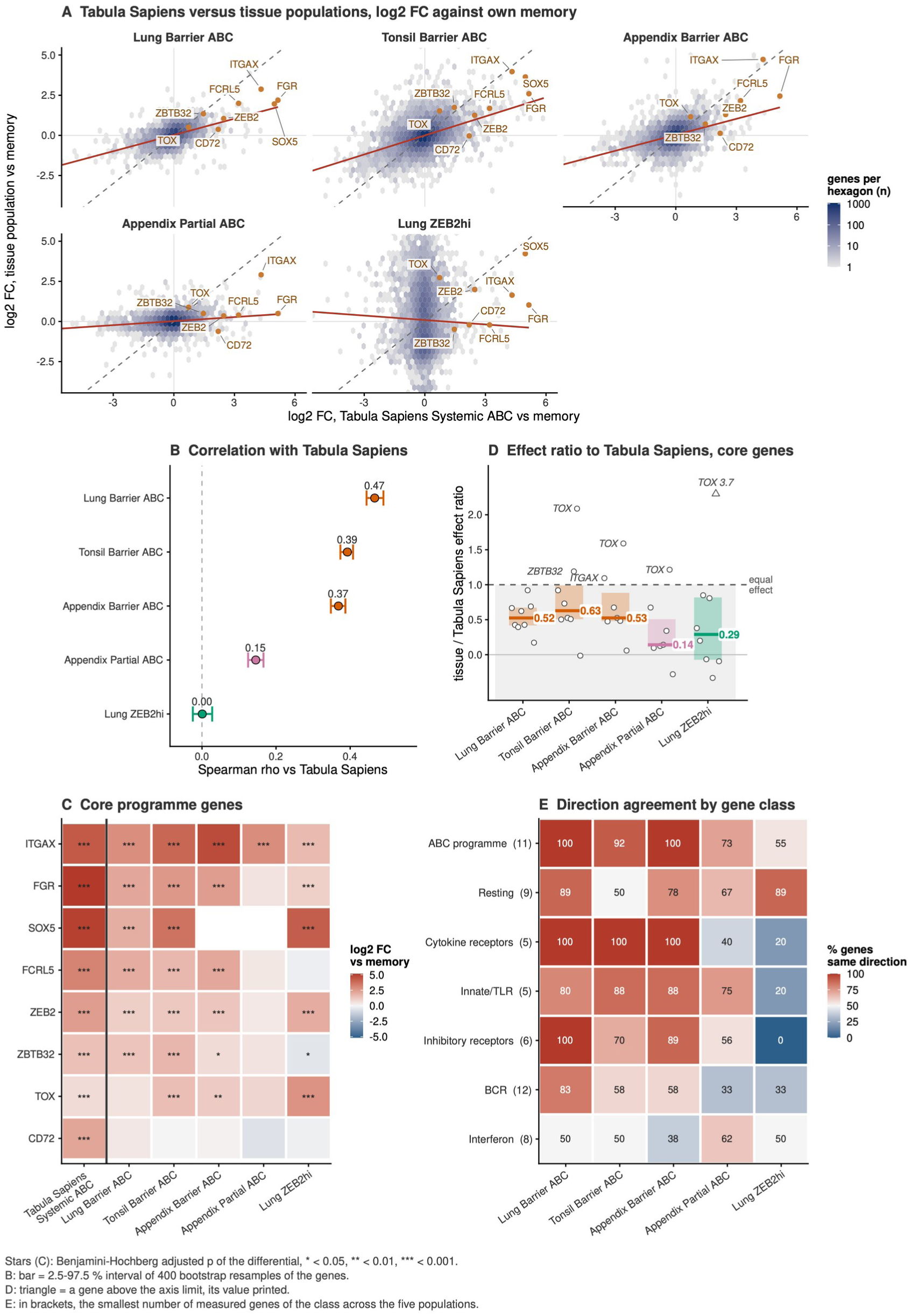
Gene-level correspondence to the Tabula Sapiens ABC reference. Each effect is a log2 fold change relative to memory B cells in the same dataset. The Tabula Sapiens reference compares Systemic ABC (cluster 9) with memory clusters 1–3 (1,541 versus 50,416 cells; nine donors). (A) Tissue-state effects plotted against the Tabula Sapiens effect for all shared genes. Each point is a gene; dashed lines indicate equal effects and red lines are fitted slopes. (B) Spearman correlations across all shared genes; the dashed line marks rho = 0. Points and numbers show the observed correlations; bars show the 2.5–97.5% interval of 400 bootstrap resamples of genes, not donors. (C) Effects for eight selected genes across the atlas and five tissue-state comparisons. Colour indicates direction and magnitude; stars mark Benjamini-Hochberg-adjusted P < 0.05 (*), < 0.01 (**) or < 0.001 (***). A blank tile indicates that the gene was not measured in that dataset. (D) Ratio of the tissue effect to the Tabula Sapiens effect for the eight core genes of C, chosen beforehand as ABC markers (SOX5 was not measured in the appendix). Each point is a gene and bars show medians; the dashed line marks equal effect magnitude and the triangle an off-scale value (TOX in lung ZEB2hi, 3.7). Sensitivity of the lung effect ratio to donor pairing is shown in Supplementary Fig. 4. (E) Percentage of measured genes in each displayed set with the same effect direction as in Tabula Sapiens. The number in parentheses is the smallest number of measured genes across the five comparisons, and classes with fewer than five measured genes in any comparison are not shown; no significance filter or test is applied to these percentages.

Barrier ABCs shared the core ABC genes with Systemic ABCs, but the magnitude of differential expression was about half as large. We first examined eight core genes chosen beforehand as ABC markers. *ITGAX*, *FGR*, *ZEB2*, *FCRL5* and *ZBTB32* were significantly increased in the atlas and in all three Barrier ABC populations (Fig. 2C). *ITGAX* and *FCRL5* were among the markers used to annotate these populations, so their increase is expected from the definitions. The correlations above span several thousand genes and are not determined by these markers. Across the eight genes, the fold changes in Barrier ABCs were about half to two thirds of those in Systemic ABCs (median ratio 0.63 in tonsil, 0.53 in appendix and 0.52 in lung; Fig. 2D). Appendix Partial ABC and lung ZEB2hi reached less than a third of the atlas effect size (median ratio 0.14 and 0.29, respectively). The smaller magnitude in Barrier ABCs may reflect lower expression of these genes in tissue ABCs, or higher expression in the tissue memory B cells used as comparator. Tissue ABCs may also represent a less polarised stage of the same differentiation, of which Systemic ABCs would be the end state. To determine whether the rest of the programme was also preserved, we next examined the direction of change in larger groups of genes with related functions.

We grouped genes into seven hand-curated classes and, for each class and tissue population, calculated the percentage of genes showing the same direction of change as in the atlas, defined as either increased or decreased expression relative to memory B cells in both datasets (Fig. 2E). For the ABC-programme class, this agreement reached 92–100% across the three Barrier ABC populations, compared with 73% in appendix Partial ABC and 55% in lung ZEB2hi. Among the other gene classes, agreement was consistently high across the three Barrier ABC populations for cytokine-receptor genes (100%), innate/TLR genes (80–88%) and inhibitory-receptor genes (70–100%). Agreement was lower and more variable for BCR genes (83% in lung versus 58% in tonsil and appendix) and resting-state genes (50–89%) and was limited for interferon genes (38–50%). In appendix Partial ABC and lung ZEB2hi, agreement was also lower for cytokine-receptor genes (40% and 20%, respectively), inhibitory-receptor genes (56% and 0%) and BCR genes (33% in both populations).

The lung comparison was the only analysis performed without pairing Barrier ABC and memory B-cell samples from the same donor. To assess the impact of this difference, we repeated the analysis using paired samples from the 38 donors with at least 20 cells in each population (Supplementary Fig. 4A,B). The results were similar: the correlation with the atlas remained 0.47, the median effect ratio was 0.44 compared with 0.52 in the unpaired analysis, and all eight core genes retained the same direction of change.

Together, these analyses indicate that Barrier ABC populations from the tonsil, appendix and lung retain a broadly conserved ABC transcriptional programme, with an observed magnitude approximately half that of atlas ABCs. This conservation extends to genes involved in cytokine sensing, Toll-like receptor signalling and inhibitory receptor pathways (Fig. 2E). In contrast, interferon-stimulated genes showed limited conservation, suggesting a greater influence of local environmental cues than of ABC identity, while BCR-signalling genes showed substantial conservation primarily in the lung. Appendix Partial ABC and lung ZEB2hi populations showed weaker conservation of the atlas ABC programme. Overall, these findings suggest that tissue and atlas ABCs share a conserved framework of activation and regulatory signalling, while differing in their responses to local microenvironmental cues and potentially in their functional properties.

### *TBX21* and *CR2* expression varies among populations that share the ABC programme

We next examined canonical ABC markers that could vary despite this gene-level concordance (Fig. 3). *ITGAX* and *ZEB2* were higher in Systemic ABC cells and in tonsil and lung Barrier ABC cells than in memory B cells of the same donors (paired comparisons, adjusted P < 0.01 for each), and the median difference had the same direction in the three appendix donors (Fig. 3A). *TBX21* transcripts, in contrast, were detected in a much smaller fraction of Barrier ABC cells than of Systemic ABC cells. The median percentage of cells with detectable *TBX21* per eligible donor was 24.2% in Systemic ABC, 3.8% in tonsil Barrier ABC and 2.9% in lung Barrier ABC while it was 9.1% across the three appendix donors (Fig. 3B). Detection in tonsil and lung Barrier ABC cells nevertheless exceeded that in the memory B cells of the same dataset in unpaired donor-level comparisons: 3.8% against 0.8% in tonsil (Holm-adjusted P = 1.9 × 10⁻⁵) and 2.9% against 0% in lung (P = 2.0 × 10⁻⁴). In Tabula Sapiens, the corresponding values were 24.2% in Systemic ABC cells against 2.5% in memory B cells (P = 1.5 × 10⁻⁵). *TBX21* detection in memory B cells also differed among datasets (2.5% in Tabula Sapiens, 0.8% in tonsil, 4.8% in appendix and 0% in lung), so part of the difference among ABC populations may reflect assay sensitivity rather than biology.

**Figure 3.**
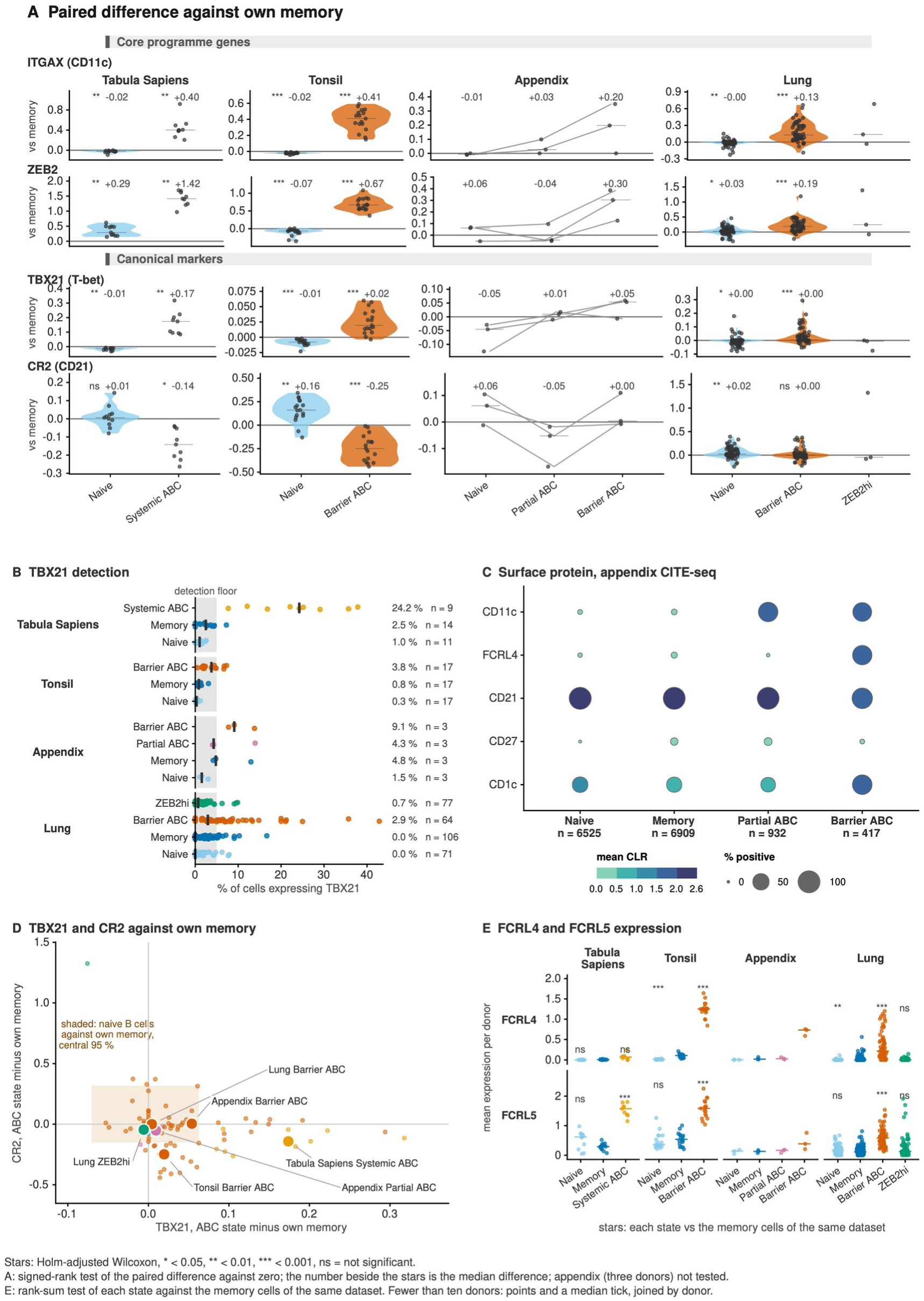
ABC programme markers across datasets. (A) Per-donor mean expression relative to that donor’s memory B cells for ITGAX, ZEB2, TBX21 and CR2, including naive and ABC annotations where present. Each point is a donor; short bars show medians. Display scales are specific to each dataset and are defined in Methods. Stars mark paired Wilcoxon comparisons with memory after Holm correction where tested; the three appendix donors are shown without a test. (B) Percentage of cells with at least one TBX21 count, summarised per donor and state. The grey band marks the detection floor of the assays; medians and numbers of donors are printed at the right. Comparisons with memory use unpaired Wilcoxon tests with donors as units and Holm correction across the tests of the panel; appendix (three donors) is descriptive. (C) Antibody-derived tag measurements in the appendix cells annotated by RNA and protein. Dot size shows the percentage with a centred-log-ratio antibody signal above 1 and colour the mean centred-log-ratio signal; cell counts are printed beneath the states. (D) Per-donor TBX21 and CR2 differences from local memory, using the same measurements as A; large symbols denote state medians and the shaded area the central 95% of naive B cell values. (E) Per-donor FCRL4 and FCRL5 expression across naive, memory and ABC annotations. Points are donors and bars are medians. These panels measure transcripts except for the appendix antibody data in C.

*CR2*, which encodes CD21, showed a different pattern from *TBX21*. Its expression was lower than in local memory B cells in Systemic ABCs (median paired difference in log-normalised expression −0.14, where a negative value means lower expression in ABCs; adjusted P < 0.05) and tonsil Barrier ABCs (−0.25; P < 0.001), but not in appendix or lung Barrier ABCs (median difference 0.00 in both; not significant in lung; Fig. 3A). When comparing the two markers, *CR2* and *TBX21* did not follow the same pattern across tissues (Fig. 3D). Tonsil Barrier ABCs had reduced *CR2* expression, similar to Systemic ABCs, but showed lower *TBX21* detection. In contrast, lung Barrier ABCs showed neither reduced *CR2* expression nor high *TBX21* detection. The *FCRL* genes also showed different patterns: *FCRL5* expression was higher than in memory B cells in Systemic ABCs and all three Barrier ABC populations, whereas *FCRL4* was increased in Barrier ABCs but not in Systemic ABCs (Fig. 3E). Together, these results show that *ITGAX*, *ZEB2* and *FCRL5* were consistently increased across ABC populations, while *TBX21*, *CR2* and *FCRL4* varied between tissues. Thus, although ABCs share several canonical markers, their expression patterns differ across tissues rather than defining a single uniform phenotype.

To determine whether these transcript-level patterns were also visible at the protein level, we used the antibody measurements available for the same annotated cells in the appendix CITE-seq dataset (Fig. 3C). CD11c protein was detected on both appendix ABC populations but on few naive or memory B cells, whereas FcRL4 protein was largely restricted to Barrier ABC cells. CD21 remained detectable on approximately 85% of Barrier ABC cells and 99% of Partial ABC cells, although its signal was lower on Barrier ABC cells than on appendix memory B cells. These protein profiles matched the appendix transcript data for all three markers: *ITGAX* was increased in both ABC populations, *FCRL4* in Barrier ABC cells only, and *CR2* was unchanged in Barrier ABC cells (Fig. 2C and Fig. 3A,E). Appendix Barrier ABC cells were therefore CD11c+ FcRL4+ without the marked loss of CD21 classically used to define ABCs in blood. Because these antibodies contributed to the appendix annotation, the protein profiles are not independent of it. T-bet was not included in the antibody panel.

Together, these analyses indicate that the canonical ABC markers do not vary as a single set across tissues. *ITGAX*, *ZEB2* and *FCRL5* were increased in Systemic ABC cells and in the three Barrier ABC populations, in line with their place in the shared programme. In contrast, *TBX21* was detected in far fewer Barrier ABC than Systemic ABC cells, *CR2* was reduced only in Systemic ABC and tonsil Barrier ABC cells, and *FCRL4* was increased only in the tissue populations. Overall, these findings suggest that *ITGAX*, *ZEB2* and *FCRL5* are more closely associated with the conserved ABC state, whereas *TBX21*, *CR2* and *FCRL4* show greater tissue-dependent variation, potentially reflecting differences in local environmental signals. Consequently, marker combinations established in blood may not fully capture ABC populations in tissues.

### ABC identity and associated gene modules along a pseudotime trajectory in blood and tissue

We next asked whether the tissue environment influences ABC differentiation, either by promoting progression towards the ABC state or by shaping the functional modules acquired during this process. To investigate this, we used Slingshot to order Tabula Sapiens B cells along a pseudotime trajectory from naive B cells, through memory B cells, to the Systemic ABC cluster (Fig. 4A; gene sets in Supplementary Fig. 5B). Because the start and end points were predefined, this trajectory represents an inferred ordering of cells rather than a direct measure of differentiation over time.

**Figure 4.**
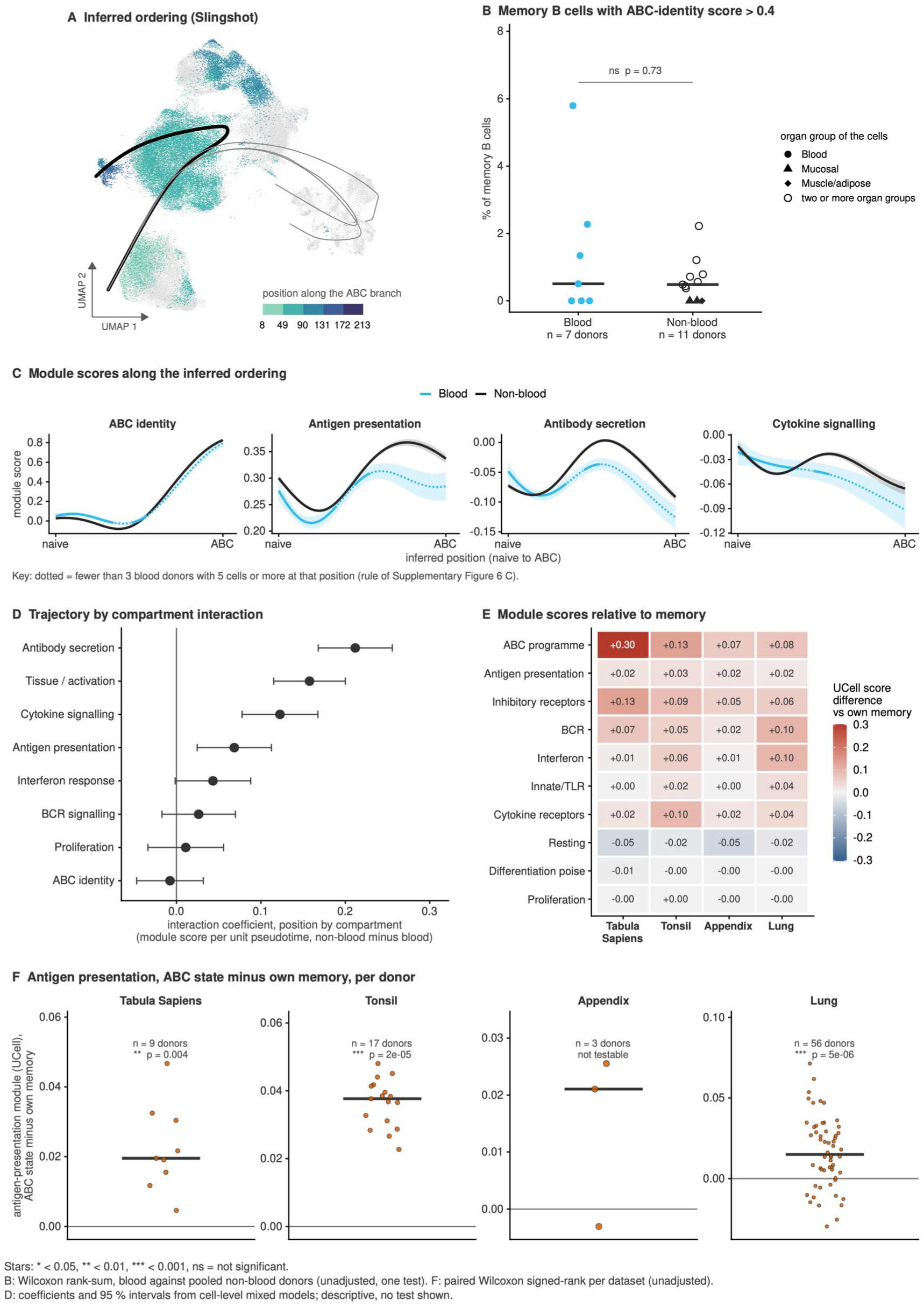
Compartment-associated profiles along an inferred ABC ordering. (A) Tabula Sapiens embedding with 31,209 cells assigned to the Slingshot branch ending at ABC cluster 9 coloured by inferred position; other cells are grey. The start and endpoint were specified when fitting the curves. (B) Percentage of memory B cells with an ABC-identity score (AddModuleScore) above 0.4 in the blood and in the pooled non-blood samples of each donor, for donor groups with at least 20 memory B cells (seven blood and 11 non-blood groups; cardiovascular cells excluded). Memory comprises clusters 1–3. Points are donor groups, bars are medians and point shape gives the organ group of the cells; the comparison uses an unpaired Wilcoxon rank-sum test (P = 0.73). (C) Fitted AddModuleScore profiles for four displayed gene sets along the inferred branch, shown separately for blood and non-blood cells; ribbons are 95% confidence bands from compartment-specific fits. The blood curve is dotted where fewer than three blood donors contribute at least five cells; Supplementary Fig. 6 shows the cell and donor coverage along this axis. (D) Position-by-compartment coefficients from mixed models with a donor intercept for eight gene sets. Points are coefficients and bars 95% intervals; the models treat cells as observations and the coefficients are descriptive, with no test shown. (E) Mean within-dataset difference from memory in ten UCell scores for the Systemic ABC cluster and the three tissue Barrier ABC states. Colours and printed values encode the score difference, not a direct comparison of absolute scores across datasets. (F) Per-donor difference between the ABC population and memory B cells in the 13-gene antigen-presentation-machinery UCell score in Tabula Sapiens (nine donors), tonsil (17), appendix (three) and lung (56). Paired Wilcoxon P = 0.0039, 1.5 × 10⁻⁵ and 5.4 × 10⁻⁶ in Tabula Sapiens, tonsil and lung, respectively; appendix was not formally tested. C–F use the same 13-gene antigen-presentation set; all gene sets are listed in Supplementary Fig. 5B.

Before examining this trajectory, we tested whether tissue memory B cells were more likely to display an ABC-like profile than their blood counterparts. If the tissue environment promoted progression towards the ABC state, we would expect a higher frequency of ABC-like memory B cells in tissues. We therefore calculated, for each donor, the percentage of memory B cells with an ABC-identity score above 0.4, comparing blood with pooled non-blood samples (Fig. 4B). This percentage was below 6% in all donor groups, with no significant difference between blood (seven donor groups) and non-blood samples (11 donor groups; Wilcoxon rank-sum P = 0.73). Thus, tissue memory B cells did not show a greater tendency towards the ABC state than those in blood.

We then examined how the different module scores changed along the inferred trajectory in blood and non-blood cells (Fig. 4C). We compared how each module’s gene expression score changed along the trajectory between compartments (Fig. 4D). A positive coefficient indicates a stronger increase of the score in non-blood cells, and a coefficient of zero indicates the same change in both compartments. The ABC-identity score increased along the trajectory in both compartments, following nearly identical curves (Fig. 4C) and showing a coefficient close to zero (Fig. 4D). In contrast, antigen-presentation, antibody-secretion and cytokine-signalling scores reached higher values in non-blood cells, with positive coefficients indicating stronger increases along the trajectory. The tissue-residency and activation module (*CD69*, *RGS1*, *CXCR4*, *CXCR6*, *ZNF683*, *ITGA1* and *CD101*) showed a similar pattern (Fig. 4D), although this difference was expected, because the module consists of markers of tissue residency and activation, which are by definition more highly expressed in tissue. Interferon-response, BCR-signalling and proliferation scores showed no comparable differences between compartments (Fig. 4D).

Most non-blood cells in this analysis came from lymphoid tissues. The statistical model accounted for differences between donors but used individual cells as observations. Because the analysis included many more non-blood cells (30,167) than blood cells (1,018), the coefficients in Fig. 4D are shown without statistical tests. Finally, the blood trajectory was poorly represented near its endpoint. Beyond pseudotime 95, blood contributed only 8 to 22 cells per interval, with at most two adequately represented donors, whereas the Systemic ABC cluster was located near pseudotime 128 (scale in Fig. 4A; Supplementary Fig. 6). Differences between the blood and tissue curves near the endpoint are therefore less certain.

We then scored gene sets in single cells with UCell. A UCell score ranges from 0 to 1 and is higher when the genes of a set rank among the most highly expressed genes in that cell. We used these scores to compare Systemic ABCs and the three Barrier ABC populations with memory B cells from their respective datasets (Fig. 4E). Across all datasets, ABC populations had higher scores for the ABC-programme, inhibitory-receptor, BCR, interferon and antigen-presentation-machinery gene sets, and lower scores for the resting-state gene set. The values below are the mean score in ABCs minus the mean score in memory B cells of the same dataset. The largest differences were observed for the ABC-programme score (+0.30 in Systemic ABCs and +0.07 to +0.13 in Barrier ABCs) and the inhibitory-receptor score (+0.13 and +0.05 to +0.09, respectively). In contrast, the antigen-presentation-machinery score showed only small increases (+0.02 to +0.03), while proliferation and differentiation-poise scores (the latter from genes that prepare B cells for plasma cell differentiation) remained similar to those of memory B cells (absolute differences of approximately 0.01 or less). These findings suggest that ABCs retain a modestly increased expression of antigen-presentation machinery across compartments.

Because antigen presentation has been proposed as a function of ABCs (McGrath et al., 2024), we examined the antigen-presentation-machinery UCell score in more detail, comparing ABCs and memory B cells at the donor level (Fig. 4E,F). The mean score was higher in Systemic ABCs than in memory B cells in all nine eligible Tabula Sapiens donors (paired P = 0.0039). Similarly, Barrier ABCs showed higher scores in all 17 tonsil donors (P = 1.5 × 10⁻⁵), 43 of 56 paired lung donors (P = 5.4 × 10⁻⁶) and two of three appendix donors, for whom no statistical test was performed (Fig. 4F). Although these differences were small, they were consistent across donors and tissues. Thus, ABCs showed modestly increased expression of antigen-presentation-machinery genes compared with local memory B cells, but this increase was not more pronounced in tissues.

Together, these findings suggest that ABC identity is broadly conserved across blood and tissues, with no clear evidence that the tissue environment promotes further progression towards the ABC state. Although trajectory analysis suggested tissue-associated differences in functional gene expression programmes, including higher antigen-presentation scores, these were not reflected in a greater ABC-associated increase relative to local memory B cells. An effect of the tissue environment that also extended to local memory B cells would not be detected in these comparisons.

### Transcriptional correspondence across tissues is selective for Barrier ABC populations

The previous analyses established similarities between tissue ABC populations and the Tabula Sapiens reference but did not determine whether the ABC populations resemble one another between the tissues. We therefore compared the independently annotated tonsil, appendix and lung populations directly, without relying on the atlas reference.

We first generated a joint embedding using 3,700 cells per tissue, in which ABC populations showed partial overlap (Fig. 5A). To quantify this overlap, we calculated a cross-tissue mixing index for each cell by dividing the proportion of its 15 nearest neighbours originating from another tissue by the proportion expected under complete mixing (Fig. 5B). An index of 1 indicates complete mixing, whereas 0 indicates that all neighbours come from the same tissue. The median index across donors was 0.35 for Barrier ABCs, compared with 0.44 for memory B cells and 0.41 for naive B cells. Thus, Barrier ABCs showed partial cross-tissue mixing, although somewhat less than other B cell populations, consistent with tissue-associated transcriptional differences.

**Figure 5.**
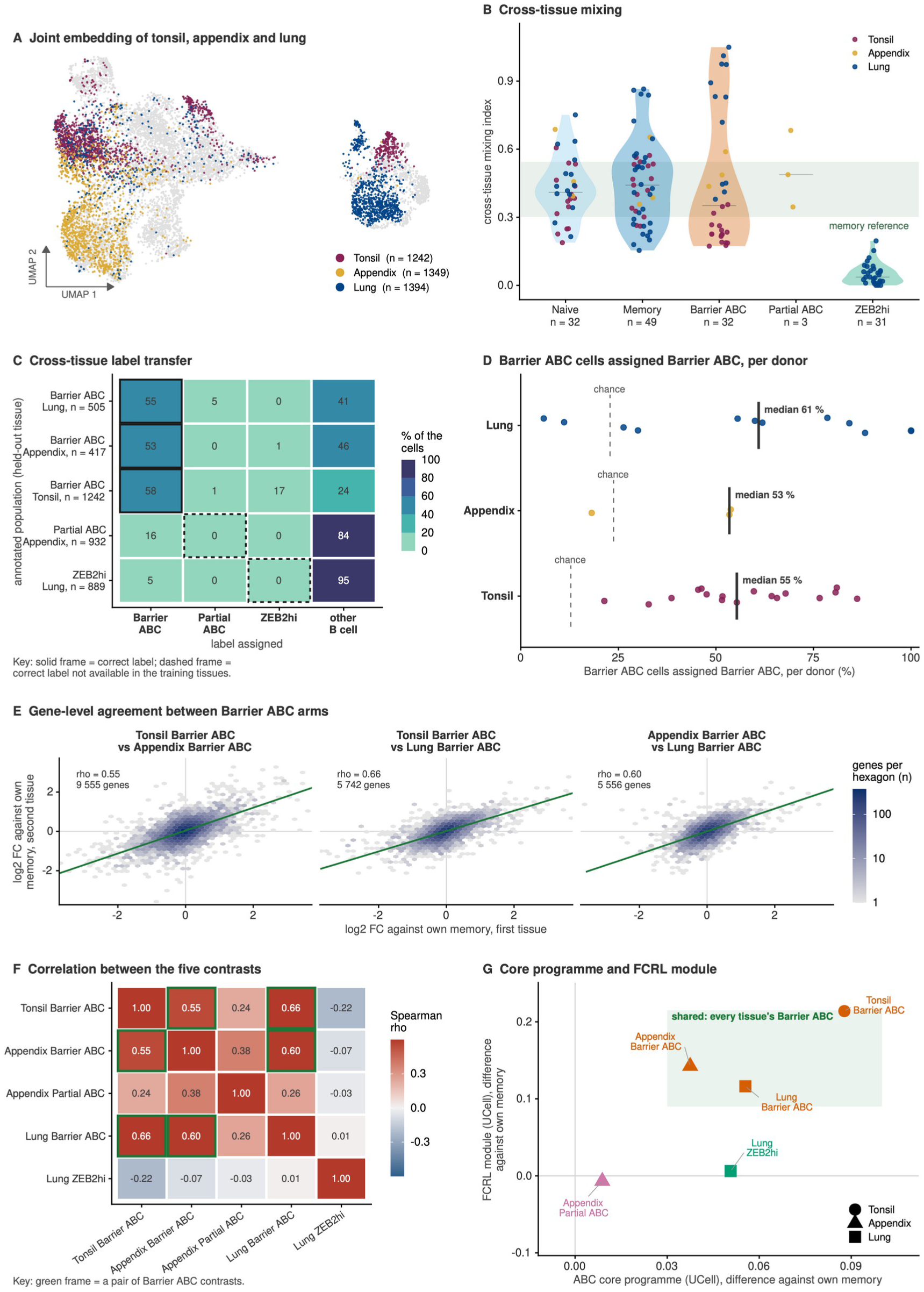
Transcriptional correspondence among tonsil, appendix and lung states. (A) Joint UMAP built from all three datasets after integration. Cells of the ABC populations are coloured by source tissue (tonsil, n = 1,242; appendix, n = 1,349; lung, n = 1,394); the remaining sampled B cells are grey. Colours in this panel encode tissue, not ABC annotation. (B) Cross-tissue mixing index: for each cell, the observed share of its 15 nearest neighbours from other tissues divided by the share expected from the sampled tissue proportions. Points are donor-state means for groups with at least ten cells, violins show their distributions where available, and short bars are donor medians. The shaded band is the interquartile range of the memory-state donors. No test is shown. (C) Predictions for the Barrier ABC, Partial ABC and ZEB2hi cells of each held-out tissue from a 15-nearest-neighbour classifier trained on cells from the other two tissues in the joint embedding. Rows give the percentage of cells assigned each label; the label other B cells is also available. The Barrier ABC frequency in the training tissues is 13%, 24% and 23% when tonsil, appendix and lung, respectively, are held out. Appendix Partial ABC and lung ZEB2hi cells cannot receive their own label because these states are absent from the corresponding training tissues. (D) Barrier ABC recovery for donors with at least ten such cells in the held-out tissue. Each point is the percentage of that donor’s Barrier ABC cells assigned the same label; vertical bars show the median across donors (tonsil, 17; appendix, three; lung, 12). Dashed marks show the chance reference of each tissue. Supplementary Fig. 7 examines k = 5–100. (E) Pairwise comparison of independently fitted Barrier ABC-versus-memory effects for all shared genes, without a significance filter. Points are genes. (F) Spearman correlations between all five tissue-state effects on their shared genes; outlined cells indicate the three Barrier ABC pairs. (G) Mean within-dataset differences from memory in the ABC-core and FCRL UCell scores for each tissue state. These gene sets partly overlap with genes used to define the annotations.

We next tested whether Barrier ABCs could be recognised across tissues by training a classifier on cells from two tissues and predicting the labels of cells from the third (Fig. 5C). All B cells outside the ABC populations were grouped under one alternative label, other B cells. When each tissue was held out in turn, 58% of tonsil, 53% of appendix and 55% of lung Barrier ABC cells received the Barrier ABC label. To assess whether this exceeded chance expectations, we compared these percentages with the proportion of Barrier ABCs in the two training tissues, which was 13%, 24% and 23%, respectively. Recovery was therefore 4.5, 2.2 and 2.4 times higher than these references. Most remaining cells were assigned to other B cells (24%, 46% and 41%, respectively), while 17% of tonsil Barrier ABC cells received the ZEB2hi label.

These results were broadly consistent across donors. Median recovery was 55% in tonsil, 53% in appendix and 61% in lung, exceeding the corresponding chance reference in all 17 eligible tonsil donors, two of three appendix donors and 10 of 12 lung donors (Fig. 5D). Recovery was also stable across neighbourhood sizes from k = 5 to 100 (Supplementary Fig. 7). We further tested whether the results depended on donor imbalance, as one donor contributed 70% of appendix Barrier ABC cells, or on Harmony correction, which could artificially increase similarity between tissues. Limiting sampling to 30 cells per donor and population yielded recoveries of 66%, 54% and 64%, respectively. Classification in an uncorrected principal-component space gave recoveries of 69%, 47% and 42%, despite a mixing index close to zero for every state (Supplementary Fig. 7D). Recovery therefore remained above the chance references without donor-dominated sampling or dataset correction.

In contrast, the other two ABC annotations (Partial ABC and ZEB2hi) showed little correspondence across tissues. Among appendix Partial ABC cells, 84% were assigned to other B cell populations and only 16% to Barrier ABC (Fig. 5C and Supplementary Fig. 7B). Similarly, 95% of lung ZEB2hi cells were assigned to other B cell populations and only 5% to Barrier ABC, with minimal cross-tissue mixing (median index 0.04; Fig. 5B). However, 86% of ZEB2hi cells originated from a single study lacking annotated memory B cells, limiting comparisons involving this population (Supplementary Fig. 8). None of the 6,585 ZEB2hi cells exceeded the threshold for a transitional B cell signature (Supplementary Fig. 9).

To assess correspondence independently of the joint embedding, we compared the gene expression differences between Barrier ABCs and memory B cells, calculated separately in each tissue across all shared genes (Fig. 5E,F). These differences correlated across tissues, with coefficients of 0.55 for tonsil versus appendix, 0.66 for tonsil versus lung and 0.60 for appendix versus lung. Correlations were weaker for appendix Partial ABCs (0.24–0.38) and absent or negative for lung ZEB2hi (−0.22 to 0.01; Fig. 5F). The lung Barrier ABC correlations remained similar when the analysis was restricted to 38 paired donors (0.65 and 0.62 with tonsil and appendix, respectively) or to healthy donors (0.62 and 0.59; Supplementary Fig. 4A).

Barrier ABCs from all three tissues also scored higher than their respective memory B cell populations for the curated ABC-core and FCRL gene sets (Fig. 5G). In contrast, appendix Partial ABCs showed little difference for either score, while lung ZEB2hi cells scored higher only for ABC-core. In lung, these differences were positive in 38 of 38 paired donors for ABC-core and 37 of 38 for FCRL (Supplementary Fig. 4E). However, the FCRL score is not an independent validation, as it includes genes used in the original annotations.

Together, these analyses support a shared transcriptional programme among Barrier ABCs from tonsil, appendix and lung, detectable through cross-tissue classification, concordant gene expression differences and shared gene signatures. However, their incomplete overlap and moderate classification recovery indicate that tissue-associated differences remain. In contrast, appendix Partial ABCs and lung ZEB2hi cells show substantially less correspondence with this shared Barrier ABC programme.

### Some appendix B cell clones contain both Barrier ABC and Partial ABC cells

The appendix contained two transcriptionally distinct ABC populations: Barrier ABCs, which shared the atlas ABC programme, and Partial ABCs, which showed only limited similarity. We therefore asked whether these populations arise from distinct B cell lineages or share clonal ancestry despite their transcriptional differences. Using immunoglobulin heavy-chain sequences from three appendix donors, we identified clones among 293 Barrier ABC and 559 Partial ABC cells (Fig. 6; Supplementary Fig. 10). Twelve clones contained cells from both populations, significantly more than the average of 3.09 expected when cell-state labels were randomly shuffled within donors (P = 0.0005; Fig. 6F and Supplementary Fig. 10A). This indicates that Barrier ABCs and Partial ABCs can share clonal ancestry despite their distinct transcriptional profiles.

**Figure 6.**
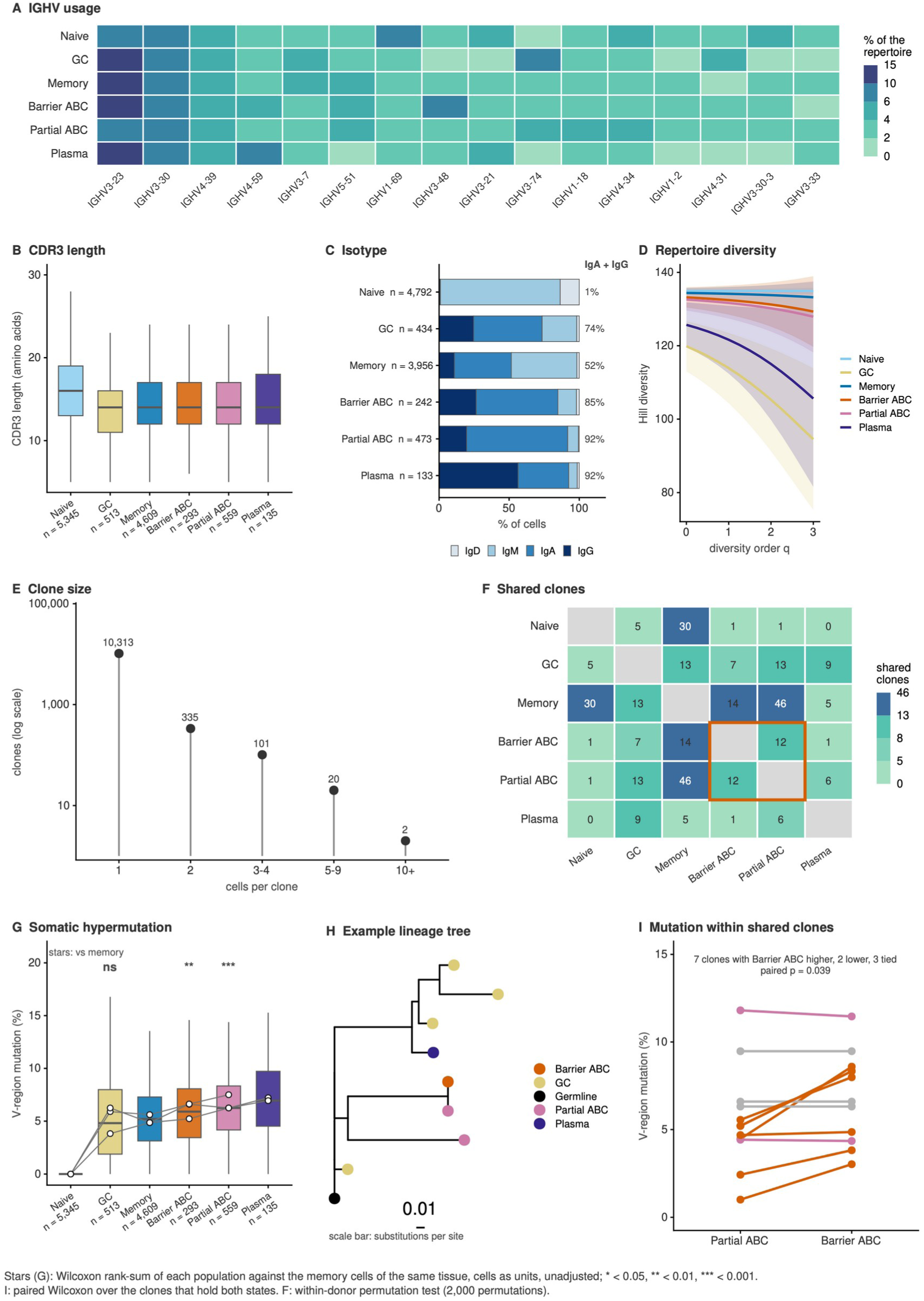
Appendix immunoglobulin repertoires and shared clones. Data derive from three appendix donors; clones were called within donor using productive heavy chains. (A) Heavy-chain V-gene frequencies within each population. (B) Heavy-chain CDR3 amino-acid lengths; the number of recovered sequences is printed under each population. (C) Isotype composition among cells with an assigned heavy-chain isotype. The printed n is the number of cells with an isotype assignment in that population; the overlaid number is the percentage assigned IgA or IgG. (D) Hill diversity curves after subsampling each population to 135 sequences; ribbons show intervals from 200 resamples. (E) Numbers of clones by sampled clone size, on a logarithmic count scale. (F) Numbers of clones containing cells from both populations, after assigning clones separately within each donor. Barrier ABC and Partial ABC share 12 clones versus a mean of 3.09 in 2,000 within-donor state-label permutations (one-sided empirical P = 0.0005); 11 shared clones occur in donor 362; donor-level permutation and clone-threshold sensitivity are shown in Supplementary Fig. 10. (G) V-region mutation frequencies of recovered heavy chains. Boxes summarise cells pooled across donors; white points and connecting lines are donor medians where at least ten cells were available. Stars compare pooled cell distributions with memory by unadjusted two-sided Wilcoxon rank-sum tests (ns, P ≥ 0.05; *P < 0.05; **P < 0.01; ***P < 0.001) and are not donor-level tests. (H) Illustrative IgPhyML tree for one clone from donor 362, rooted on the inferred germline; tips are recovered sequences coloured by annotated state and the scale bar represents 0.01 substitutions per site. (I) Mean mutation frequency of Barrier ABC and Partial ABC sequences within each of their 12 shared clones, joined by clone; seven are higher in Barrier ABC, two in Partial ABC and three are tied. The mutation comparison across alternative clone thresholds is shown in Supplementary Fig. 10D.

However, these shared clones were mostly found in a single donor. Of the 12 clones containing both Barrier ABC and Partial ABC cells, 11 were identified in donor 362, one in donor 318 and none in donor 343. In donor 362, the number of clones shared between the two populations was also higher than expected from randomly shuffled cell-state labels (11 versus 2.7, P = 0.0005; Supplementary Fig. 10B). This result was maintained when different criteria were used to define clones, although the evidence for shared clonal ancestry remained concentrated in one donor. We also examined whether either population shared clones with conventional memory B cells. Barrier ABCs shared 14 clones with memory B cells, compared with 46 for Partial ABCs, although the memory B cell population was considerably larger (4,609 cells with assigned heavy chains; Fig. 6F).

We next compared the repertoires of these populations. Approximately 96% of assigned clones were singletons, and neither V-gene usage nor complementarity-determining region 3 (CDR3) length differed clearly between populations (Fig. 6A,B,E; diversity curves at equal sampling depth in Fig. 6D). This is in line with the similar variable gene family usage of FCRL4+ and FCRL4− memory B cells in tonsil (Liu et al., 2018). Among cells with an isotype assignment, 84.7% of Barrier ABC and 91.8% of Partial ABC cells were class switched, compared with 51.6% of memory cells (Fig. 6C). Their pooled median V-region mutation frequencies were 5.90%, 6.25%, and 5.21%, respectively (Fig. 6G). These values are consistent with antigen-experienced populations. A lineage tree from one shared clone also contained germinal-centre and plasma cells, showing that these phenotypes can be clonally related (Fig. 6H).

Among the 12 clones shared by Barrier ABCs and Partial ABCs, Barrier ABCs had a higher mutation frequency in seven clones, a lower frequency in two, and an equal frequency in three (Fig. 6I). Overall, this difference was statistically significant when clones were defined using the original sequence-distance thresholds (0.12–0.15; paired P = 0.039), but not with a stricter threshold of 0.10, which allows less sequence variation between cells of the same clone (P = 0.16; Supplementary Fig. 10D). Given the small number of shared clones, most of which came from a single donor, these results cannot establish whether one phenotype precedes the other. Nevertheless, they show that Barrier ABCs and Partial ABCs can belong to the same clonal lineages despite their distinct transcriptional profiles.

Together, these findings show that Barrier ABCs and Partial ABCs are transcriptionally distinct but can share clonal ancestry. Both populations are predominantly class-switched and highly somatically mutated, suggesting a likely history of germinal centre maturation.

### Egress-associated and inhibitory transcripts vary among tissue ABC populations

The presence of Barrier ABCs across tissues raises the question of whether these cells are locally retained or recirculate between blood and tissues. To investigate this, we examined the expression of genes involved in lymphocyte trafficking, tissue positioning and inhibitory signalling across the three tissues (Fig. 7A–C). Compared with local memory B cells, Barrier ABCs showed reduced expression of several genes associated with lymphocyte egress and recirculation, although the strength of this pattern varied across tissues (Fig. 7A). In tonsil, *S1PR1*, *SELL*, *CCR7* and *CXCR4* were consistently lower in all 17 paired donors, while *KLF2* was lower in 11 of 17. All five genes were also lower in each of the three appendix donors, although the small donor number precluded formal statistical testing at the donor level. In lung, *CXCR4* and *CCR7* were lower in 51 of 56 and 37 of 56 paired donors, respectively, and remained significant after multiple-testing correction, unlike *KLF2*, *S1PR1* and *SELL*. These differences also persisted in an analysis restricted to 38 paired lung donors (Supplementary Fig. 4B,E). Importantly, Barrier ABCs had greater sequencing depth than their memory B cell counterparts, indicating that their reduced transcript levels were not due to lower sequencing depth (Supplementary Fig. 11A).

**Figure 7.**
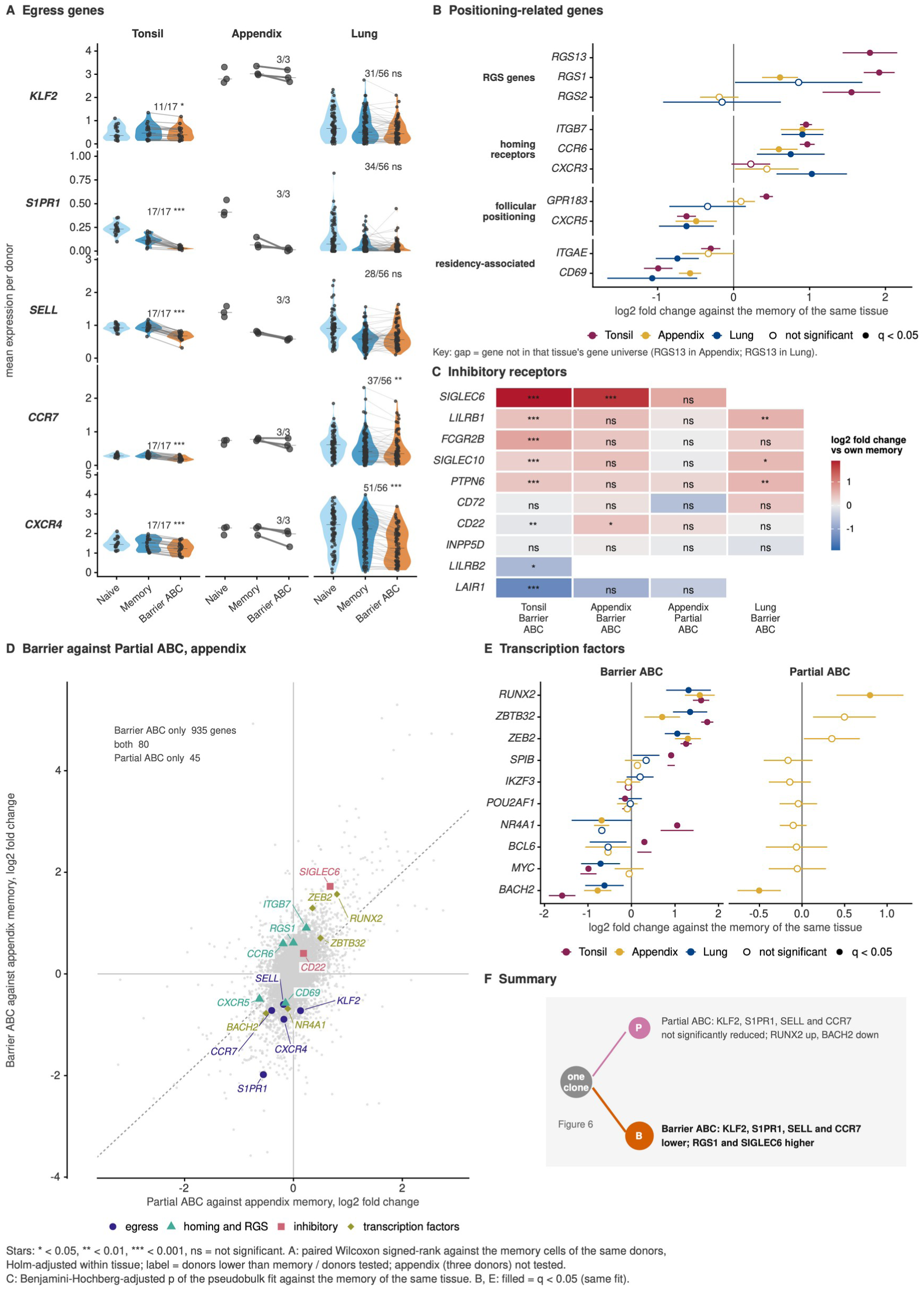
Egress-associated and inhibitory transcripts in tissue ABC states. (A) Per-donor mean expression of five egress-associated genes in naive, memory and Barrier ABC cells from tonsil, appendix and lung. Lines join states within donor; labels report the number of donors with lower Barrier ABC than memory expression. Paired Wilcoxon tests were Holm-corrected within tissue where run (tonsil, 17 donors; lung, 56); appendix has three donors and no formal test. (B) Pseudobulk log2 fold changes relative to local memory for RGS, homing and conventional residency-associated genes. Points are fitted effects, bars are 95% intervals, and filled symbols denote adjusted P < 0.05. (C) Pseudobulk effects for inhibitory-receptor-related genes across the indicated tissue-state comparisons; colour encodes effect magnitude and stars the adjusted significance of each comparison (*P < 0.05, **P < 0.01, ***P < 0.001). Gaps in B and blank tiles in C indicate genes absent from that dataset’s gene set after expression filtering. (D) Appendix Barrier ABC-versus-memory effects plotted against Partial ABC-versus-memory effects for each shared gene. Highlighting indicates selected gene classes and significance in the separate comparisons; the dashed line denotes equal effects. Counts of genes significant in one or both comparisons do not test the difference between those two effects. (E) Selected transcription-factor transcript effects relative to local memory in Barrier ABC (tonsil, appendix and lung) and Partial ABC (appendix only). Points are fitted effects, horizontal lines 95% intervals, and filled symbols denote adjusted P < 0.05. (F) Schematic relating the appendix clonal overlap in Fig. 6 to the expression differences in D. The proposed relationship is a hypothesis; neither temporal order nor migration was measured.

This reduction in egress markers was not accompanied by an increase in the conventional residency-associated transcripts *CD69* and *ITGAE* (Fig. 7B). *ITGB7* and *CCR6* were increased in Barrier ABCs from all three tissues, and *RGS1* in tonsil and appendix. *RGS13* was increased in tonsil while it was not detected in appendix Barrier ABC or memory B cells and was not retained in the lung gene set. *CD69* and *CXCR5* were decreased in all three tissues. At the module level, a lower egress score coincided with a higher *RGS* score in all 17 tonsil donors, two of three appendix donors and 34 of 56 lung donors (Supplementary Fig. 11B).

We next examined genes involved in inhibitory regulation of B cell activation (Fig. 7C). Compared with local memory B cells, Barrier ABCs showed increased expression of several inhibitory receptors, although their distribution varied across tissues. *SIGLEC6* was higher in tonsil and appendix, while *LILRB1*, *SIGLEC10* and *PTPN6*, which encodes the inhibitory signalling phosphatase SHP-1, were higher in tonsil and lung. *FCGR2B* was increased only in tonsil. *SIGLEC6* could not be evaluated in lung because its expression was too low to meet the criteria for statistical testing. Together with the reduced expression of egress-associated genes, these findings suggest that Barrier ABCs have a transcriptional profile compatible with tissue retention and increased inhibitory regulation.

Because Barrier ABCs and Partial ABCs can share clonal ancestry in the appendix (Fig. 6), we next asked whether the transcriptional features associated with tissue retention and inhibitory regulation were shared by both populations. We compared their respective gene expression changes relative to local memory B cells (Fig. 7C,D). *KLF2*, *S1PR1*, *SELL* and *CCR7* were reduced in Barrier ABCs but not significantly in Partial ABCs, while *SIGLEC6* was significantly increased only in Barrier ABCs. This pattern was part of a broader transcriptional distinction: across all genes, 935 were significantly altered only in Barrier ABCs, 45 only in Partial ABCs and 80 in both populations (Fig. 7D). This combination of shared and population-specific changes was also apparent among transcriptional regulators. *RUNX2* was increased and *BACH2* decreased in both populations, whereas *ZBTB32* and *ZEB2* were significantly increased only in Barrier ABCs (Fig. 7E). In contrast, genes associated with antibody secretion showed mixed expression changes without a consistent pattern (Supplementary Fig. 11C).

Together, these findings identify a transcriptional profile in Barrier ABCs characterised by reduced expression of egress and recirculation genes, altered tissue-positioning signals and increased expression of inhibitory regulators. This profile was observed across tissues, although its strength varied, and was not accompanied by the conventional *CD69* and *ITGAE* residency signature. In the appendix, these features were more apparent in Barrier ABCs than in Partial ABCs, despite their shared clonal ancestry, suggesting that distinct tissue-associated phenotypes can emerge within the same B cell lineages (Fig. 7F). Overall, these observations are consistent with reduced recirculation and increased inhibitory regulation in Barrier ABCs.

### Paired blood and tonsil samples reveal a related protein phenotype

Our transcriptomic analyses identified a shared ABC programme across tissues, alongside tissue-associated differences in genes involved in cell positioning and regulation. We next asked whether these transcriptional patterns were also reflected at the protein level and how ABC-associated markers differed between blood and tissue. To address this, we reanalysed our previously published spectral flow cytometry dataset of paired blood and tonsil B cells from four donors, using a panel of 25 proteins and a viability dye (Courey-Ghaouzi et al., 2026). We also included two unpaired spleen samples for descriptive comparison (Fig. 8). Our previous analysis, based on CD24 and CD27, showed similar ABC subset distributions in blood and tonsil, but higher frequencies of FcRL4, CD86 and CD69 expression among tonsil ABCs. Here, we used CD11c and NKG7 to define populations that could be compared with the ABC-associated transcriptional features identified above. *NKG7*, previously reported in an ABC subset (Reyes et al., 2023), was increased relative to memory B cells in the Systemic ABC cluster and all three Barrier ABC populations, but not significantly in appendix Partial ABCs (Fig. 1D and Supplementary Fig. 1A). Combining CD11c and NKG7 resolved three populations within the B cell gate: CD11c−, CD11c+ NKG7− and CD11c+ NKG7+ cells (Fig. 8A; Supplementary Fig. 12). CD11c+ NKG7+ cells represented 0.58–1.15% of tonsil B cells and 0.58–4.99% of blood B cells, and were also detected in both spleen samples. The frequencies of the three populations did not differ detectably between paired blood and tonsil samples (Fig. 8B).

**Figure 8.**
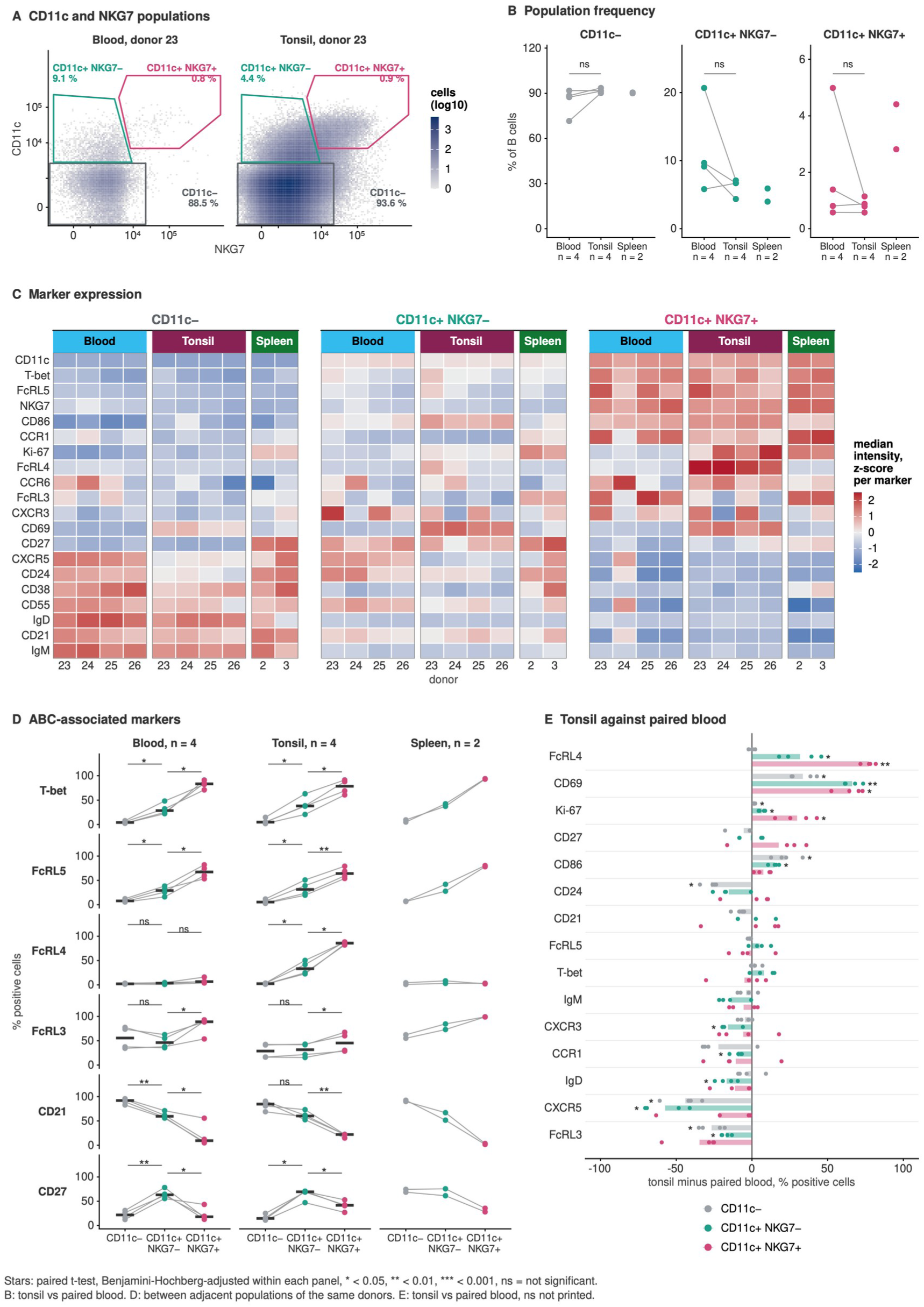
CD11c and NKG7 protein phenotypes in blood and tonsil. Spectral cytometry used 25 protein markers and a viability dye on blood and tonsil from four paired donors; two spleens are shown descriptively. (A) Representative CD11c-by-NKG7 gates for blood and tonsil from donor 23. Percentages are fractions of the parent B cell gate, following exclusion of germinal-centre, plasma and transitional B cells; the full gating hierarchy is shown in Supplementary Fig. 12. (B) Percentage of parent B cells in each of the three gates. Points are donors, with lines joining paired blood and tonsil; blood-versus-tonsil comparisons use paired two-sided t tests with Benjamini-Hochberg correction across the three gates. (C) Median marker intensities by donor, tissue and gate, centred and scaled within marker. CD11c and NKG7 define the gates. (D) Percentage positive for six displayed markers, using the manual FlowJo gates. Points are donors; lines link gates within donor. Brackets compare CD11c+ NKG7+ with CD11c+ NKG7− and the latter with CD11c− cells, within tissue. Paired two-sided t tests were Benjamini-Hochberg-corrected across the tests in this panel; spleen was not tested. (E) Tonsil-minus-blood difference in the percentage positive for each marker and gate among the four paired donors. Points are donor differences, bars are their means, and stars mark paired two-sided t tests after Benjamini-Hochberg correction across the 45 marker-by-gate comparisons. For B, D and E, ns denotes adjusted P ≥ 0.05, *P < 0.05, **P < 0.01 and ***P < 0.001.

We first examined whether NKG7 expression distinguished phenotypically different populations among CD11c+ B cells. In both blood and tonsil, CD11c+ NKG7+ cells were more frequently T-bet+ and FcRL5+, and less frequently CD21+ and CD27+, than CD11c+ NKG7− cells (adjusted P ≤ 0.037 in blood and ≤ 0.013 in tonsil for all four markers; Fig. 8C,D). However, some markers differed primarily between tissues. Within the CD11c+ NKG7+ population, FcRL4 positivity was substantially higher in tonsil than in blood (85.5% versus 8.3%), whereas FcRL5 positivity was similar (65.3% versus 67.4%; Fig. 8D,E). CD69 positivity was also consistently higher in tonsil, but this increase was observed across all three populations rather than specifically among NKG7+ cells (Fig. 8E). These findings are consistent with our earlier flow cytometry analysis of FcRL4 and CD69 protein levels (Courey-Ghaouzi et al., 2026), and distinguish markers associated with the CD11c+ NKG7+ phenotype from those more broadly associated with the tonsil environment. In the two spleen samples, CD11c+ NKG7+ cells were predominantly T-bet+ and FcRL5+, but largely FcRL4− and CD21− (Fig. 8D).

We then examined whether the protein phenotype of tonsil CD11c+ NKG7+ cells was consistent with the transcriptional features of tonsil Barrier ABCs. In the RNA analysis, *FCRL5*, *CD86* and *MKI67* were increased, whereas *CR2* and *CD24* were decreased in Barrier ABCs relative to local memory B cells (adjusted P < 10⁻⁷ for each). The corresponding proteins showed similar directions of change between CD11c+ NKG7+ and CD11c+ NKG7− tonsil cells. Across the four donors, median positivity was 64% versus 31% for FcRL5, 69% versus 60% for CD86, 44% versus 26% for Ki-67, 22% versus 60% for CD21 and 25% versus 55% for CD24, respectively (Supplementary Fig. 11D). Only FcRL5 and CD21 were formally tested, while the other comparisons remain descriptive (Fig. 8D).

Together, these observations identify a CD11c+ NKG7+ B cell population in blood and tonsil with several ABC-associated protein features, including increased T-bet and FcRL5 and reduced CD21 and CD27. While these characteristics were shared between tissues, other markers, particularly FcRL4 and CD69, showed strong tissue-associated differences. Several protein expression patterns in tonsil also paralleled the Barrier ABC transcriptional profile. Thus, the protein data support the presence of both shared ABC-associated features and tissue-dependent phenotypic variation, consistent with the heterogeneity observed in our transcriptomic analyses.

## Discussion

Our findings identify a conserved ABC-associated transcriptional programme across human tissues despite substantial variation in the expression of individual markers. Barrier ABCs from tonsil, appendix and lung shared transcriptional features with Systemic ABCs and with one another, although their profiles did not fully overlap at the individual-cell level. Previous studies have identified shared ABC signatures across malaria, HIV and autoimmunity (Holla et al., 2021), as well as considerable B cell heterogeneity across human tissues (Weisel et al., 2020; Montorsi et al., 2024; Pitcher et al., 2026). Our results extend these observations by identifying which features of the ABC programme are conserved across anatomical compartments and which vary with tissue context.

The conservation of some ABC-associated genes despite variation in conventional markers has important implications for how ABCs are defined and identified. *ITGAX*, *FGR*, *ZEB2*, *FCRL5*, *ZBTB32* and *NKG7* consistently distinguished ABCs from memory B cells across the three barrier tissues and the systemic atlas. Notably, *FGR*, *ZEB2*, *ZBTB32* and *NKG7* were not used in the initial annotation of Barrier ABCs. In contrast, established ABC markers such as *TBX21*, *CR2* and *FCRL4* showed context-dependent expression. This variation may reflect differences in exposure to signals such as interferon-γ or complement-bearing antigen (Obeng-Adjei et al., 2017; Zumaquero et al., 2019), as well as technical differences in transcript detection. The anatomical restriction of T-bet-high B cells (Johnson et al., 2020) and the independent regulation of CD11c, T-bet and FcRL5 by activation signals in vitro (Kleberg et al., 2024) further suggest that conventional ABC markers need not remain tightly coupled. Although both T-bet and ZEB2 have been implicated in ABC development (Yang et al., 2022; Dai et al., 2024; Gao et al., 2024), their different expression patterns across tissues raise the possibility that they act at different stages or respond to distinct signals. An important consideration is that Barrier ABCs may correspond to previously described FCRL4+ tissue memory B cells (Ehrhardt et al., 2005, 2008; Liu et al., 2015), which share aspects of the systemic ABC programme without necessarily being direct counterparts of circulating ABCs. Our protein analysis further supports the identification of shared and tissue-dependent ABC features. CD11c+ NKG7+ B cells displayed several ABC-associated characteristics in blood, tonsil and spleen, while FcRL4 expression varied between compartments and increased CD69 expression was a more general feature of tonsil B cells. Together, these observations support *ITGAX*, *FGR*, *ZEB2*, *FCRL5*, *ZBTB32* and *NKG7* as candidate core markers for ABC identification across compartments, while *TBX21*, *CR2*, *FCRL4*, *SIGLEC6*, *LILRB1* and *FCGR2B* may be informative for characterising context-dependent phenotypes. The specificity of these markers and their ability to identify ABCs independently of conventional definitions remain to be established.

Distinguishing conserved ABC-associated features from those that vary across tissues may also help explain the functional heterogeneity attributed to ABCs. The coexistence of antigen-presentation machinery and inhibitory regulators is not necessarily contradictory. FCRL4 and FCRL5 can attenuate BCR signalling (Ehrhardt et al., 2003; Haga et al., 2007; Sohn et al., 2011), but reduced responsiveness to BCR stimulation does not preclude antigen presentation, costimulation or activation through other pathways. This distinction may help reconcile reports of attenuated BCR responses in malaria-associated ABCs (Portugal et al., 2015) with evidence of costimulatory activity, antibody secretion under T follicular helper cell support and functional heterogeneity among ABC subsets (Hopp et al., 2022; Reyes et al., 2023). Antigen-presentation signatures have also been reported in circulating and synovial T-bet+ CD11c+ B cells in rheumatoid arthritis (McGrath et al., 2024). In our analyses, the inferred ABC identity programme followed a similar pattern in blood and tissues, whereas activation, antigen-presentation and other associated programmes varied between compartments. Although these observations require donor-level validation, they suggest that cells sharing an ABC-associated programme may differ in their functional properties. It therefore remains unclear which biological properties are consistently associated with the ABC programme and which depend on the context in which it is expressed.

The anatomical environment may contribute to this heterogeneity. Reduced expression of egress-associated genes, together with differences in chemokine receptors and regulators of chemokine signalling, suggests that Barrier ABCs may respond differently to trafficking and positioning cues than conventional memory B cells. This is consistent with aspects of the phenotype of FCRL4+ memory B cells previously described near epithelial surfaces in tonsil (Ehrhardt et al., 2005), while increased expression of regulators such as *RGS1* may influence responsiveness to chemokines (Moratz et al., 2000; Han et al., 2005). Spatial studies have also identified DN2 cells within gut-associated lymphoid tissue (Montorsi et al., 2024; Pitcher et al., 2026). These observations raise the possibility that particular anatomical niches promote the acquisition or maintenance of tissue-associated ABC phenotypes. Alternatively, cells expressing an ABC programme may preferentially migrate to or be retained within these niches. Our data do not distinguish between these possibilities, nor do they establish tissue residence. Determining the anatomical localisation and migratory properties of Barrier ABCs will be important for understanding how tissue environments contribute to their phenotype.

The clonal relationships between Barrier and Partial ABCs in the appendix further suggest that ABC-associated phenotypes are not strictly determined by clonal origin. Despite their distinct transcriptional profiles, cells from both populations could belong to the same B cell clones, and their extensive class switching and somatic mutation were consistent with a history of germinal centre maturation. Clonal relationships among phenotypically distinct ABC subsets have also been described during malaria (Reyes et al., 2023). Together, these observations indicate that cells within the same B cell lineage can acquire different ABC-associated phenotypes. In the appendix, Barrier and Partial ABCs may develop from one another or emerge from a common precursor under different conditions. The more pronounced tissue-positioning and inhibitory features of Barrier ABCs raise the question of whether local signals contribute to this phenotypic diversification. However, the clonal evidence was concentrated in one donor, and transcriptional differences were assessed at the population rather than the clone level. These findings therefore establish shared clonal ancestry but do not resolve the developmental relationships between the two populations.

Several limitations should be considered. The tissue comparisons rely on independently generated datasets that differ in annotation, sequencing depth, cohort composition and health status. This is particularly relevant to the lung, where healthy and unhealthy samples were combined and some populations were strongly associated with individual source studies. Given previous descriptions of ABC-like populations in granulomatous lung diseases and tuberculosis (Phalke et al., 2020; Krause et al., 2024), tissue-associated and disease-associated effects cannot be fully separated. Differences in transcript detection also limited comparisons of selected markers. The Tabula Sapiens pseudotime analysis depends on predefined start and end points and includes relatively few blood cells near the ABC endpoint, limiting conclusions about developmental progression. The appendix repertoire analysis included only three donors, and within-clone mutation comparisons were sensitive to clone-definition thresholds. The protein analysis relied on a previously published dataset (Courey-Ghaouzi et al., 2026) of four paired blood and tonsil donors, with different population definitions from the RNA analysis, no fluorescence-minus-one controls and differences in acquisition timing between compartments. Donor age and sex were not examined. Finally, transcriptional profiles cannot directly establish signalling activity, functional properties, migration or developmental relationships.

Overall, our findings support a definition of ABC identity based on a conserved transcriptional programme rather than the expression of individual conventional markers and provide a set of candidate markers for identifying ABCs across anatomical compartments. Beyond their identification, the recurrence of ABC-associated populations across tissues, including outside the settings of chronic infection and systemic inflammation, raises the possibility that acquisition of the ABC programme is a recurring feature of B cell responses to diverse immunological stimuli. Different activation and differentiation pathways may converge on this programme, while local conditions shape its expression and associated cellular properties. This raises a broader biological question: why do B cell responses repeatedly generate cells expressing an ABC programme, and does this programme confer common biological properties across these different contexts? Addressing this question will require linking ABC transcriptional identity to developmental history, anatomical localisation and functional behaviour.

## Methods

### Ethics statement

The single-cell RNA sequencing analyses used only publicly available, de-identified datasets (Tabula Sapiens, the human tonsil atlas, the appendix CITE-seq dataset and the Human Lung Cell Atlas), which were generated under the ethical approvals and informed-consent procedures reported in the original studies (Quake & The Tabula Sapiens Consortium, 2024; Massoni-Badosa et al., 2024; Pitcher et al., 2026; Sikkema et al., 2023). For spectral flow cytometry, paired blood and tonsil samples from routine tonsillectomies, and spleen samples, were obtained with written informed consent under ethical permit 2016-53-31, approved by the Ethical Review Board at Umeå University.

### Single-cell datasets

We reanalysed four independently generated human single-cell datasets. The multi-organ reference was drawn from the ‘Tabula Sapiens – Immune’ dataset on CZ CELLxGENE (The Tabula Sapiens Consortium, 2022; Quake & The Tabula Sapiens Consortium, 2024; dataset 78b60b70-129a-4a6d-b15f-825b241eec66, schema 7.1.0; downloaded on 22 June 2026). The annotated B cell object comprised 100,810 cells from 16 donors. The organ-specific tonsil dataset was version 2.0 of the atlas of Massoni-Badosa et al. (2024; E-MTAB-13687), downloaded directly from ExperimentHub (Zenodo 8373756) on 20 July 2026. We retained the published fine annotations and Uniform Manifold Approximation and Projection (UMAP) coordinates of its naive and memory B cell compartment (211,269 cells from 17 donors), which includes the FCRL4/5+ memory B cells treated here as Barrier ABC, without reclustering it. Barrier ABC comprised the csMBC FCRL4/5+ and ncsMBC FCRL4/5+ cells (9,744 and 5,063 cells; 14,807 in total), which in the original atlas are class-switched and non-class-switched memory B cells expressing both *FCRL4* and *FCRL5*. Memory comprised csMBC and ncsMBC (66,908 cells) and naive comprised NBC (75,058 cells), all from 17 donors (annotation_20230508). MBC FCRL5+ cells, which express *FCRL5* without *FCRL4* and are described as intermediate between csMBC and FCRL4/5+ cells, and Early MBC were not assigned to any state. These definitions were used in every figure. Appendix B cells came from the CITE-seq dataset of Pitcher et al. (2026; GSE327417; downloaded on 21 July 2026), using four libraries from three donors (donors 318, 343 and 362, with two libraries from donor 362; 17,560 cells after filtering). The lung dataset was the full Human Lung Cell Atlas of Sikkema et al. (2023), which includes samples from healthy donors and from donors with disease, rather than its healthy-only core (CZ CELLxGENE dataset version 5f863718-02a6-46cb-83e7-52be988b915b; downloaded on 21 July 2026). The atlas B cell annotation provided 37,863 cells from 356 donors across 34 contributing studies; 19,332 cells were labelled healthy, and 18,531 were from disease samples. Of these cells, 483 were subsequently identified as dendritic or myeloid cells and removed (see below), leaving 37,380 cells from 353 donors (19,150 healthy and 18,230 disease). Each dataset was annotated separately before any cross-dataset comparison, as described below.

### Quality control (QC) and cell annotation in Tabula Sapiens

The Tabula Sapiens 10x B-lineage subset (Quake & The Tabula Sapiens Consortium, 2024) (137,728 B and plasma cells profiled with 10x, from 22 donors and 61 tissues) was analysed from its raw counts. Cells were excluded if they i) had a number of detected genes or total RNA counts above the median + 3 median absolute deviations (MAD) across all cells, ii) had a mitochondrial fraction above median + 3 MAD, or iii) had a haemoglobin fraction of 5% or more; the resulting upper bounds were 5,407 detected genes, 20,866 counts and 17.27% mitochondrial reads (approximately 117,140 cells remaining). Doublets were scored once on all cells with scds::cxds_bcds_hybrid (Bais & Kostka, 2020; nmax = 100); in each donor-by-tissue sample, the expected number of doublets (0.8% per 1,000 cells) with the highest scores was removed (112,430 cells and 59 tissues remaining). Genes detected in fewer than 10 cells and haemoglobin genes were also removed from the count matrix. Tissues with fewer than 100 B cells (31 of 59; 605 cells) were removed, as were eye and reproductive tissues, of which only eyelid (2,039 cells) had at least 100 B cells (109,786 cells, 16 donors, 27 tissues remaining); no organ group fell below 100 cells. Clusters were scored for B-lineage, epithelial, T, myeloid, NK, stromal and endothelial markers, and four contaminant clusters (7,017 cells) were removed: salivary epithelium (*HTN3*, *STATH*, *PRB1*), lacrimal epithelium (*LCN1*, *LACRT*, *LTF*), myeloid–B doublets (*CSF3R*, *FCGR3B*, *S100A8/9*) and one 31-cell mixed cluster (102,769 cells, 26 tissues remaining). Ambient RNA was then removed once from the raw counts of these cells with decontX (Yang et al., 2020; default settings; median contamination 4.7%); corrected counts were rounded, negative values were set to zero, and cells with fewer than 200 corrected counts were removed (102,685 cells). An intermediate embedding of these cells, built from 50 principal components corrected for donor and organ group with Harmony (Korsunsky et al., 2019) and clustered with Louvain at resolution 0.3, contained two contaminated clusters, which were removed: one with the highest mitochondrial fraction (mean 10.9%, against at most 8.5% in the other clusters) and one carrying an ambient myeloid signature (including *APOE*, *C1QA*, *C1QB*, *C1QC* and *TYROBP*) (101,254 cells remaining). For the final embedding, counts were normalised with SCTransform v2 (Choudhary & Satija, 2022; mitochondrial and ribosomal percentages regressed), and immunoglobulin variable, mitochondrial, heat-shock, immediate-early and sex-chromosome genes were excluded from the 3,000 variable genes. Fifty principal components were corrected for donor and organ group with Harmony, and cells were clustered with Louvain at resolution 0.3 and displayed by UMAP (uwot; Becht et al., 2019; 40 neighbours, minimum distance 0.35, cosine metric). Two residual low-quality clusters (442 cells) were removed: one (341 cells) had a dissociation-stress signature (immediate-early and heat-shock genes), and the other (101 cells) had high ribosomal and mitochondrial content with fewer detected genes. Two further cells belonging to these clusters were also removed. The final object comprised 100,810 cells (16 donors, 26 tissues, 12 clusters; Fig. 1). The full filtering workflow is summarised in Supplementary Fig. 13.

Each cluster was annotated manually from its marker gene expression. In the annotation shown in Fig. 1, Systemic ABC denotes cluster 9 (1,556 cells) and the memory comparator used in all analyses comprises clusters 1–3 (50,654 cells). Cluster-level marker expression and the cluster sets used in each analysis are shown in Supplementary Figs. 1 and 2.

### Cell annotation in appendix

RNA and antibody-derived tag counts from the appendix dataset (Pitcher et al., 2026) were analysed together. After per-library ambient RNA correction with decontX, doublet calling with scDblFinder (Germain et al., 2022), and hashtag demultiplexing (HTODemux, positive quantile 0.99; Stoeckius et al., 2018), cells were retained if their log-transformed feature and count totals lay within three MADs of the median across all cells, their mitochondrial fraction was below its median plus three MADs, and they were called singlets by both doublet and hashtag filters. RNA counts were log-normalised, antibody counts were centred-log-ratio normalised, and a weighted nearest-neighbour graph was built with Seurat FindMultiModalNeighbors (Hao et al., 2021; k = 20, other settings at default) from 30 RNA principal components corrected for donor with Harmony and nine principal components of all ten antibodies. Clustering of this graph (SLM algorithm, resolution 2) gave 33 clusters. Each cluster was annotated manually from its mean expression of 23 genes and 10 antibodies (Fig. 1C,D). Barrier ABC was cluster 19 (417 cells; high FcRL4 and CD11c, low CD21 and CXCR5), Partial ABC was cluster 6 (932 cells; high CD11c, no FcRL4, CD21 retained), and the memory comparator comprised ten clusters (0, 1, 4, 8, 9, 12, 13, 21, 28 and 30; 6,909 cells). In Fig. 1C the 33 clusters are displayed as seven annotated groups, in which Partial ABC is group 4 and Barrier ABC group 5.

### QC and cell annotation in lung

The harmonised lung atlas annotation labels all 37,863 of these cells (Sikkema et al., 2023) simply as B cells, so lung B cell states were defined in this study; no quality filtering was applied apart from the removal of non-B cells described below. Gene variability was measured separately in each of the 46 source datasets of the 34 studies and then averaged (scran modelGeneVar with block = dataset; Lun et al., 2016). The 2,000 most variable genes were kept, and 1,870 remained after removing immunoglobulin, T cell receptor, mitochondrial and ribosomal genes. Thirty principal components were corrected for dataset with Harmony, a nearest-neighbour graph (k = 20) was clustered with the Louvain method, and the 11 resulting clusters were annotated from their marker expression. Barrier ABC comprised cluster 3 (3,697 cells), ZEB2hi cluster 4 (6,585 cells), and memory clusters 2, 8 and 11 (12,415 cells). In Fig. 1C the 11 clusters are displayed as seven annotated groups, in which memory is group 3, Barrier ABC group 4, ZEB2hi group 5 and the B cells with few detected genes group 7. Because the atlas label ‘B cells’ was transferred automatically for the extension datasets, and 22% of the cells of cluster 6 (825 cells) had been called dendritic cells by their source studies, this cluster was sub-clustered with the algorithm used for the lung clustering (Louvain on a k = 20 shared-nearest-neighbour graph of the Harmony space). The two sub-clusters in which most cells detected none of *CD79A*, *CD79B*, *MS4A1* and *CD19* (92% and 56% of their cells) were removed (483 cells; 60% and 7%, respectively, labelled dendritic cells by their source studies). The clustering and embedding were not recomputed after this removal. The 342 remaining cells of cluster 6 had few detected genes (median 346, against 923 for lung memory B cells) and no ABC features (*ITGAX* not significantly increased relative to memory; Spearman rho with the atlas ABC programme, 0.02). They were kept in the object but assigned to no state and excluded from all comparisons. In the other lung states, at most 4% of cells had been labelled as non-B cells by their source study, and these cells expressed B cell genes. These states were defined across the full atlas, including samples from healthy donors and from donors with disease.

### Within-dataset differential expression and gene scores

For each gene-level comparison, an ABC or ZEB2hi population was contrasted with memory B cells from the same dataset. Raw counts were summed by donor and state to generate pseudobulk profiles. The Tabula Sapiens reference contrast in Fig. 2 compared cluster 9 with memory clusters 1–3, as annotated in Fig. 1. Nine donors had at least 10 cells in each arm, contributing 1,541 Systemic ABC and 50,416 memory B cells. Genes with at least 10 counts in at least two pseudobulk samples were tested in DESeq2 (Love et al., 2014) using ∼ donor + state, with Benjamini–Hochberg (BH)-adjusted P values. Effect ratios (Fig. 2D) were calculated gene by gene as the tissue log2 fold change (log2FC) divided by the Tabula Sapiens log2FC, for the eight core genes of Fig. 2C. These genes were chosen beforehand from published descriptions of ABCs, because selecting genes on their Tabula Sapiens effect would bias the ratio downwards.

For tonsil, raw counts were summed into pseudobulk samples for Barrier ABC and memory in each of 17 donors (34 samples). For appendix, pseudobulk samples comprised memory, Barrier ABC and Partial ABC from each of three donors (nine samples). For lung, integer counts were recovered from the atlas’s raw/X matrix and summed according to the donor and state assignments; donor-state groups with at least 20 cells were retained, yielding 176 pseudobulk samples from 138 donors (73 memory, 43 Barrier ABC and 60 ZEB2hi). For these three datasets, genes were filtered with edgeR::filterByExpr (Robinson et al., 2010; min.prop = 0.1), library sizes were normalised using the trimmed mean of M-values (TMM; Robinson & Oshlack, 2010), and contrasts were fitted with limma-voom (Law et al., 2014; Ritchie et al., 2015), followed by empirical Bayes moderation and BH adjustment. This retained 15,225 genes in tonsil, 9,654 in appendix and 6,264 in lung. The same filtering rule was used for the three datasets; with the default setting, which scales with the smallest group in the model, *FGR* and *ZBTB32* would have been excluded from the lung contrast. The Tabula Sapiens reference kept the DESeq2 filter described above. The tonsil and appendix models used ∼ donor + state. The two lung state-versus-memory contrasts were fitted with ∼ 0 + state, without donor pairing; no donor contributed both qualifying memory and ZEB2hi samples. For a Barrier ABC sensitivity analysis, the lung contrast was refitted with donor pairing in the 38 donors having at least 20 cells in both states, and without pairing in the same 38 donors; the paired fit was also repeated after leaving out each source study in turn (15 fits) and within each of the six studies with paired donors (Supplementary Fig. 4). As a further sensitivity analysis, the same unpaired model and gene filter were applied to healthy donors only (disease annotated as normal in the atlas; 55 donors and 76 pseudobulk samples, of which 21 Barrier ABC and 37 memory; 4,552 genes; Supplementary Fig. 4A). In the lung source matrix, 23 gene symbols, all non-coding RNA families or pseudogenes, were shared by several Ensembl identifiers (640 rows); the first row of each was used, and none of these genes is shown in the figures.

For donor-level RNA displays, expression and transcript detection were summarised separately within each donor-state group with at least 10 cells. Transcript detection was defined as at least one count for the gene. For Fig. 3, Tabula Sapiens, tonsil and appendix counts of the 10 selected genes were divided by the total counts of the cell, multiplied by 10,000 and transformed with log1p, whereas lung expression was taken from the log-normalised values supplied with the atlas; these displays were therefore interpreted only within each dataset. CITE-seq antibody measurements in the appendix were taken from the same annotated cells. Rank-based UCell scores (Andreatta & Carmona, 2021) were computed per cell on log-normalised counts and compared with memory cells within each dataset; gene membership and gene-level displays are provided in Supplementary Fig. 5. The 13-gene antigen-presentation-machinery set used in Fig. 4C–F comprised *CIITA, RFX5, RFXAP, RFXANK, CD74, SPPL2A, CTSS, LGMN, IFI30, MARCH1/MARCHF1, CD83, LAMP1* and *ARL8B* (the *MARCH1* symbols denote one gene). The ordering analysis in Fig. 4A–D instead used Seurat AddModuleScore (Tirosh et al., 2016) on the SCT assay with 50 control genes and eight separate gene sets. The ABC-identity, tissue-residency and activation, and antigen-presentation scores were computed on all cells of the trajectory object, and the five other scores on the 31,209 cells of the ABC branch (Supplementary Fig. 5B). Its ABC-identity score contained eight genes, against 12 in the UCell ABC-programme score; both analyses used the same 13-gene antigen-presentation set. The complete sets and dataset-specific inclusions of *LILRB2* and *IFNGR2* are listed in Supplementary Fig. 5B.

### Inferred trajectory and cross-tissue correspondence

Slingshot (Street et al., 2018) was fitted to the first 30 Harmony dimensions of Tabula Sapiens B cells after excluding the uncertain TOX+ cluster (203 cells; one of the 12 clusters in Supplementary Fig. 1), which left 100,607 cells. A stratified subsample of up to 2,000 cells per cluster was used to infer trajectories with naive cluster 0 specified as the start and ABC cluster 9 as an endpoint (set.seed(1)). All cells were projected onto the four fitted curves and assigned to the nearest fitted curve; Fig. 4 shows the branch ending at cluster 9. Module profiles along the branch were fitted separately for blood and non-blood cells with Gaussian generalised additive models (mgcv::gam, score ∼ s(pseudotime, k = 5), thin-plate regression spline; Wood, 2011); bands show the fit ± 1.96 standard errors. For each of eight modules, a linear mixed model of standardised score against standardised position, compartment and their interaction included a random donor intercept and no random slope (lmerTest::lmer, restricted maximum likelihood, Satterthwaite P value for the interaction term; Kuznetsova et al., 2017); interaction P values were adjusted across the eight modules with the BH method. Cell and donor coverage along the branch is shown in Supplementary Fig. 6. The compartment comparison of memory B cells with an ABC-identity score above 0.4 used donor-compartment groups with at least 20 memory cells (seven blood and 11 pooled non-blood groups; cardiovascular cells excluded) and an unpaired two-sided Wilcoxon rank-sum test.

For the joint tonsil, appendix, and lung analysis, the cells of each tissue were split into the annotated ABC populations and all other B cells; the former were sampled down to 1,500 cells where more were available and the latter to 2,200, without donor stratification. Cells whose assignment changed afterwards were relabelled without recomputing the embedding, and the classifier and mixing index were computed on the final labels: 258 sampled tonsil MBC FCRL5+ cells were treated as other B cells, and of 106 sampled lung cluster 6 cells, 60 were removed as non-B cells and 46 were left unassigned. The cells analysed as ABC populations therefore comprised 1,242 tonsil Barrier ABC cells, 1,349 appendix cells (417 Barrier ABC and 932 Partial ABC) and 1,394 lung cells (505 Barrier ABC and 889 ZEB2hi; Fig. 5A). We selected the 1,500 genes with the highest variance of log-normalised expression across all sampled cells, among the genes shared by the three datasets and after excluding immunoglobulin, T cell receptor, mitochondrial and ribosomal genes, standardised their expression, calculated 30 principal components, and corrected for dataset using Harmony. UMAP (30 neighbours, minimum distance 0.3, cosine metric) was used for display. A 15-nearest-neighbour cross-tissue mixing index was calculated in the Harmony space as the observed fraction of neighbours from another tissue divided by the fraction expected from the sampled tissue proportions, then averaged within donor and state for donors with at least ten cells. For leave-one-tissue-out classification, class::knn with k = 15 and Euclidean distance in the same Harmony space was trained on all cells of the other two tissues and evaluated on the Barrier ABC, Partial ABC and ZEB2hi cells of the held-out tissue. Labels were Barrier ABC, Partial ABC, ZEB2hi or other B cell, where present in the training tissues; appendix Partial ABC and lung ZEB2hi cells could therefore not receive their own label. The chance reference for Barrier ABC recovery was its fraction of training cells (13% for tonsil, 24% for appendix and 23% for lung as held-out tissue). Tied votes were resolved at random (set.seed(1)); the cell subsampling was performed without a fixed seed. Results were also examined for k from 5 to 100, with the vote-tie range calculated explicitly (Supplementary Fig. 7). Because one donor contributed 70% of appendix Barrier ABC cells, classification was repeated with donor-balanced sampling (at most 30 cells per donor and class; 20 draws) and, separately, in the uncorrected principal-component space (Supplementary Fig. 7D); the mixing index was computed only after integration, as it is not informative without it. Correlations among tissue-specific pseudobulk log2FC (Fig. 5E,F), and between each tissue contrast and the Tabula Sapiens reference (Fig. 2A,B), used all genes shared by the compared contrasts, without filtering by adjusted P value (9,555 genes for tonsil versus appendix, 5,742 for tonsil versus lung, 5,556 for appendix versus lung, and 6,011 for lung Barrier ABC versus Tabula Sapiens). Intervals for the correlations with the reference are the 2.5–97.5% percentile intervals of 400 bootstrap resamples of genes.

For the transitional-cell control in Supplementary Fig. 9, a 30-gene signature ranked on bone-marrow transitional versus naive B cells of the Domínguez Conde et al. (2022) cross-tissue reference was scored with UCell in the lung dataset; the threshold applied in the lung was 0.4068. Using the retained reference scores outside bone marrow, transitional versus naive cells were separated with an area under the curve (AUC) of 0.906 (61 versus 12,691 cells), with 0.95% of naive cells above the applied threshold. This is not a held-out estimate.

### Appendix immunoglobulin repertoire

We retrieved the eight Sequence Read Archive (SRA) runs corresponding to the four appendix CITE-seq libraries. Cell barcodes and unique molecular identifiers (UMIs) from the 28-base read and complementary DNA (cDNA) sequences from the 90-base read were assembled with TRUST4 v1.1.9 (Song et al., 2021), restricting accepted barcodes to the 17,560 transcriptome quality-controlled cells. IgBLAST v1.22.0 (Ye et al., 2013) and Change-O MakeDb (Gupta et al., 2015) were used to annotate variable regions and obtain IMGT-gapped alignments; constant-region calls from native AIRR-format IgBLAST output were merged by sequence identifier. Chains were retained if productive, assigned variable (V) and joining (J) genes, supported by at least two UMIs, and bearing a junction of at least nine bases divisible by three. The chain with the highest UMI support was kept per cell and locus. This produced 27,166 productive chains before subsequent clone filtering. V-region somatic mutation frequency was measured with SHazaM over informative IMGT V-region positions, including replacement and silent changes.

Heavy-chain clones were called separately for each donor with SCOPer hierarchical clustering (Gupta et al., 2017) of junction nucleotide sequences sharing V and J genes and junction length. The length-normalised Hamming-distance threshold was estimated for each donor with SHazaM findThreshold (method = “density”), giving 0.122 for donor 362. For donors 318 and 343 this estimation failed, and a fixed threshold of 0.15 was used. Paired light chains were used to annotate subgroups but did not subdivide the heavy-chain clone identifiers used in the figures. After clone filtering, six plotted cell populations contributed 11,454 productive heavy chains from distinct cells and 10,771 clones; MZ-like and contaminating T cell labels were excluded from those six-population displays. The within-donor label-permutation test of clones shared by Barrier ABC and Partial ABC used 11,616 heavy chains, including MZ-like cells but excluding the T cell contaminants. State labels were shuffled within donor 2,000 times while clone membership and donor-level state sizes were retained (set.seed(1)); the one-sided P value was (1 + number of permutations with overlap at least as large as observed)/2,001. Within each shared clone, the mean mutation frequency of each state was compared using a two-sided paired Wilcoxon signed-rank test, with clone as the unit. Alternative clone thresholds from 0.10 to 0.25 were evaluated by rerunning clone calls and the same within-donor overlap permutation, including a donor-specific permutation for donor 362 (Supplementary Fig. 10). The thresholds shown also include one estimated per donor from a gamma-gamma fit (0.24, 0.27 and 0.21). The illustrative tree in Fig. 6H was reconstructed from a clone containing at least four heavy chains with dowser (Hoehn et al., 2022) and IgPhyML (Hoehn et al., 2019).

### Spectral flow cytometry

The paired blood and tonsil cytometry data are those of our previous study (Courey-Ghaouzi et al., 2026), where sample collection and the staining workflow are described; they were reanalysed here with new gates. Briefly, LIVE/DEAD Blue and surface antibodies were applied before FoxP3 Fix/Perm treatment (eBioscience, 30 minutes at room temperature), FoxP3 Wash/Perm and intracellular staining for Ki-67, T-bet, and NKG7. The panel comprised 26 parameters, namely 25 proteins and the viability dye; the channel labelled DAF measured CD55 (decay-accelerating factor). Fluorochrome conjugates were: Ki-67 BUV395, CD19 BUV496, CD69 cFluor UV570, FcRL4 BUV661, IgD BUV737, CD21 BV421, CD3 BV480, IgM BV605, CD27 BV650, CD11c BV786, CD55 BB515, CD45 Alexa Fluor 532, FcRL5 RealBlue 613, CXCR5 BB700, T-bet RB780, NKG7 PE, CD24 PE-CF594, CD86 PE-Cy5, CCR1 PE-Cy5.5, CXCR3 PE-Cy7, CCR6 PE-Fire 810, FcRL3 Alexa Fluor 647, CD10 APC-R700, CD4 APC-Fire 750 and CD38 APC-Fire 810. Blood and tonsil samples from four matched donors and two additional spleens were acquired on a five-laser Cytek Aurora at the Karolinska Center for Molecular Medicine using SpectroFlo 3.3.0. Tonsils were acquired on 12 May 2025, and blood and spleens on 13 May 2025. Single-stained Ultracomp ebeads (ThermoFisher Scientific) for 25 fluorochromes, a LIVE/DEAD Blue cell control and unstained beads were acquired as spectral references with the analysis using the unmixed FCS files. Gene symbols are written in capitals in italics (for example *FCRL4*) and the corresponding proteins as FcRL4.

Manually defined FlowJo 10.10.1 gates were imported into R using CytoML (Finak et al., 2018) and flowWorkspace and applied with their saved transformations. Lymphocytes, singlets, viable CD45+ and CD19+ CD3− B cells were selected; germinal-centre (CD38-high, CD55-low), plasma (CD38-high, CD24-low) and transitional (CD24-high, CD38-high) B cells were excluded before analysis (representative blood and tonsil gating in Supplementary Fig. 12). The three displayed populations were defined using the CD11c and NKG7 gates drawn on a concatenation of 20,000 parent B cells per sample and applied to each sample separately in FlowJo display coordinates. Events outside all three gates were not allocated to a population. Percent-positive values used the marker gates saved in the FlowJo workspace, held common across the three populations within a sample; each threshold was the lower bound of a rectangular gate drawn manually on CD11c+ B cells. The thresholds for T-bet, FcRL4, CD21, CD69, CD86, CXCR3, FcRL3, IgD, IgM and NKG7 were identical in all ten samples; those for FcRL5, Ki-67, CXCR5 and CCR1 were common to blood and tonsil and set separately for spleen; and those for CD27 and CD24 were set per sample. No fluorescence-minus-one controls were included. CD55, CD38, and CCR6 had no positivity gate and were reported by signal intensity only; the two spleens used the same CD21 threshold as the blood and tonsil samples. Median transformed intensities were centred and scaled separately by marker for the heat map.

### Statistical analysis

In donor-level RNA summaries and cytometry comparisons, each donor contributed one value per population, and donors were treated as the unit of replication. Within-dataset pseudobulk models used donor pairing for Tabula Sapiens, tonsil, and appendix, but not for the primary lung contrasts; a separate lung Barrier ABC sensitivity analysis paired the 38 eligible donors. Paired blood-versus-tonsil and within-donor flow comparisons used two-sided paired t tests across the four donor pairs, with BH correction within the comparison family specified for each panel; the two spleens were descriptive. Paired donor-level RNA module or expression comparisons used Wilcoxon signed-rank tests where indicated; in Fig. 3A the per-donor difference from memory was tested against zero, with Holm correction within each gene. Unpaired donor-level comparisons (Fig. 1B, Fig. 3B and Fig. 4B) used Wilcoxon rank-sum tests, with Holm correction across the tests of the panel in Fig. 1B and Fig. 3B. Gene-level correlations and effect ratios treated genes, not donors, as observations; the clone-overlap permutation treated heavy-chain clone membership within donor as fixed. No across-donor inference is assigned to the pooled sequence-level comparisons in Fig. 6G. Analyses were run in R 4.6.1 with Seurat 5.5.1 (Hao et al., 2024), sctransform 0.4.3, harmony 2.0.5, scran 1.40.0, scds 2.0.0, decontX 1.10.0, scDblFinder 1.26.7, limma 3.68.4, edgeR 4.10.1, DESeq2 1.52.0, slingshot 2.20.0, UCell 2.16.0, class 7.3.23, mgcv 1.9.4 (generalised additive models), lmerTest 3.2.1 (mixed models), SCOPer 1.5.0, SHazaM 1.3.2, Change-O 1.3.4, dowser 2.4.1, CytoML 2.24.0 and flowWorkspace 4.24.0.

## Data availability

The single-cell datasets analysed in this study are publicly available: Tabula Sapiens (CZ CELLxGENE, dataset 78b60b70-129a-4a6d-b15f-825b241eec66), the human tonsil atlas (E-MTAB-13687; Zenodo 8373756), the appendix CITE-seq dataset (GSE327417) and the Human Lung Cell Atlas (CZ CELLxGENE, dataset version 5f863718-02a6-46cb-83e7-52be988b915b). The blood and tonsil flow cytometry data were published previously (Courey-Ghaouzi et al., 2026). The cell-level annotations generated in this study and the spleen flow cytometry data will be deposited in a public repository upon publication.

## Code availability

The analysis code will be deposited in a public repository upon publication.

## Acknowledgements

We thank the blood, tonsil and spleen donors who took part in this study. We thank the Tabula Sapiens Consortium, Massoni-Badosa and colleagues (tonsil atlas), Pitcher and colleagues (appendix CITE-seq dataset) and Sikkema and colleagues (Human Lung Cell Atlas) for making their data publicly available. Flow cytometry data were acquired at the Center for Molecular Medicine, Karolinska University Hospital, whose high-performance computing cluster was used for the computational analyses.

## Funding

The study was supported by grants to CS from the Swedish Research Council (2019-0194 and 2023-01943), Åke Wiberg Foundation (M18-0076), Magnus Bergvall Foundation (2017-02043 and 2018-02656), and Karolinska Institutet (FS-2020:0007 and FS-2022:0010). ADCG was supported by a PhD grant from Karolinska Institutet (2020-00878).

## Author contributions

ADCG performed all analyses and the flow cytometry experiments, and wrote the manuscript. MF provided the paired blood and tonsil samples and the spleen samples. CS supervised the study, acquired funding and contributed to writing the manuscript.

## Competing interests

The authors declare no competing interests.

## Declaration of generative AI use

During the preparation of this manuscript, the authors used Claude (Anthropic) to assist with writing analysis code and scripts, revising and editing the text. The authors reviewed and edited the output and take full responsibility for the content of the publication.

---

**Supplementary Figure 1.**
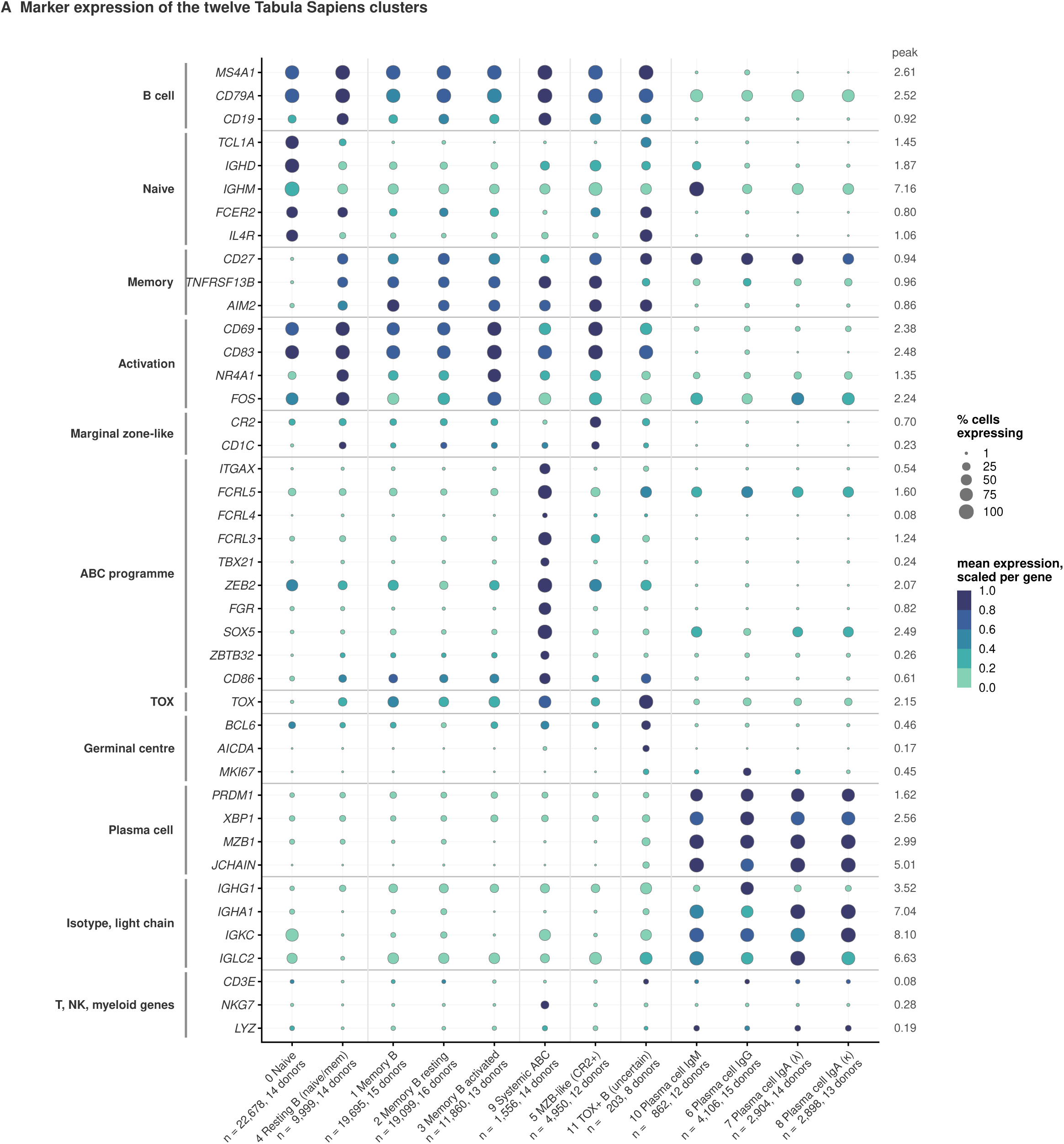
Marker expression across the Tabula Sapiens B cell clusters. Dot plot of the 12 clusters in the 100,810-cell Tabula Sapiens B cell object (Fig. 1A). Columns identify clusters and give their cell counts; rows show genes associated with B cell identity, maturation, activation, ABC states and other indicated lineages. Dot size represents the percentage of cells with detectable expression, and colour represents mean expression scaled separately for each gene. The unscaled maximum for each gene is shown at right. Cluster 9 is Systemic ABC, and clusters 1–3 are memory.

**Supplementary Figure 2.**
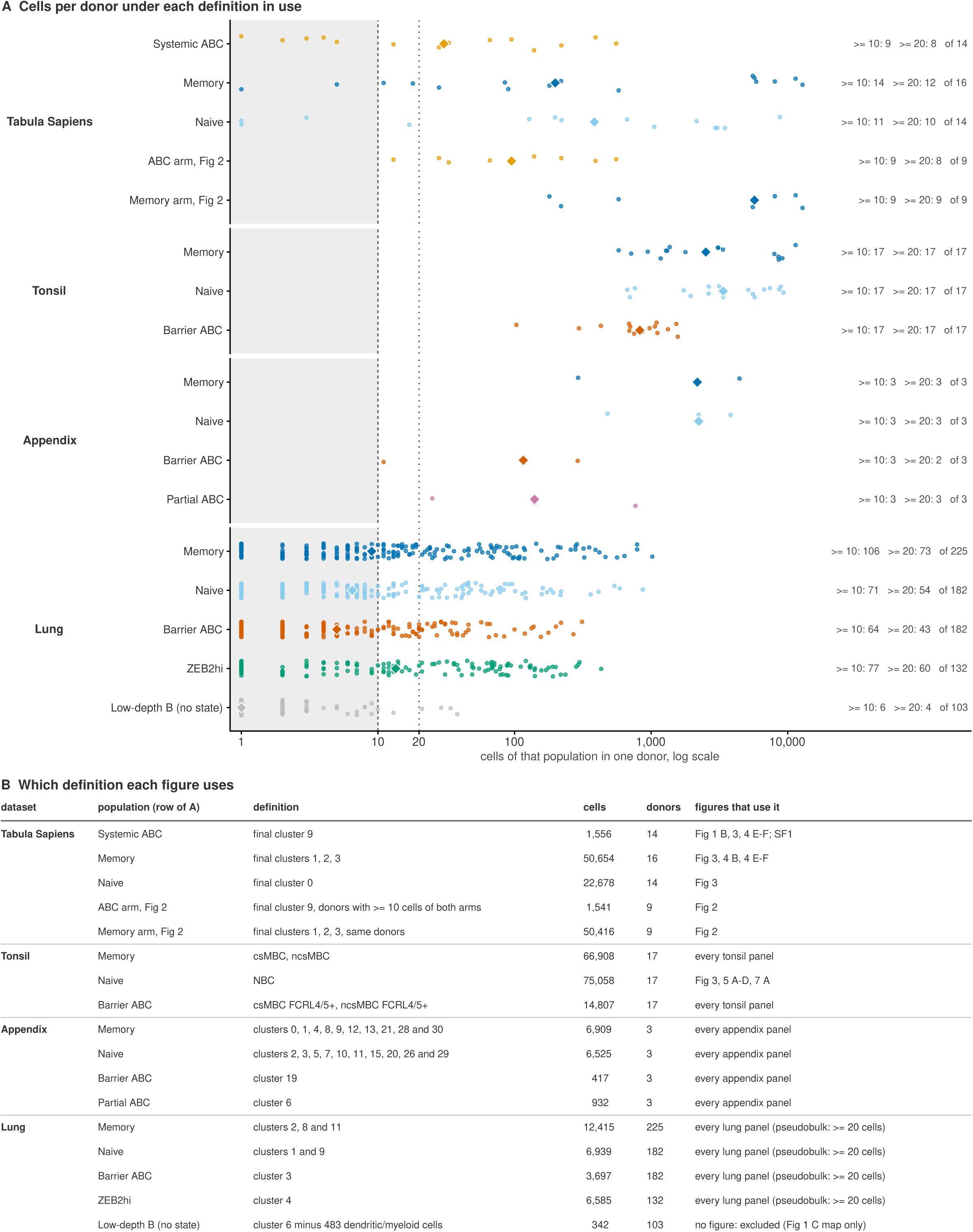
Donor representation and population definitions across analyses. (A) Cell counts per donor for each population, using the definition applied in each analysis. Each point is a donor with at least one cell in that population, diamonds mark medians, and dotted lines indicate 10 and 20 cells. Counts at right give the numbers of donors meeting each threshold out of those represented in that row; donors with no cells are omitted. (B) Source labels or clusters, total cell and donor counts, and main-figure panels using each definition. The lung cluster of B cells with few detected genes (342 cells from 103 donors), which was assigned to no state, is listed for completeness and is used in no comparison.

**Supplementary Figure 3.**
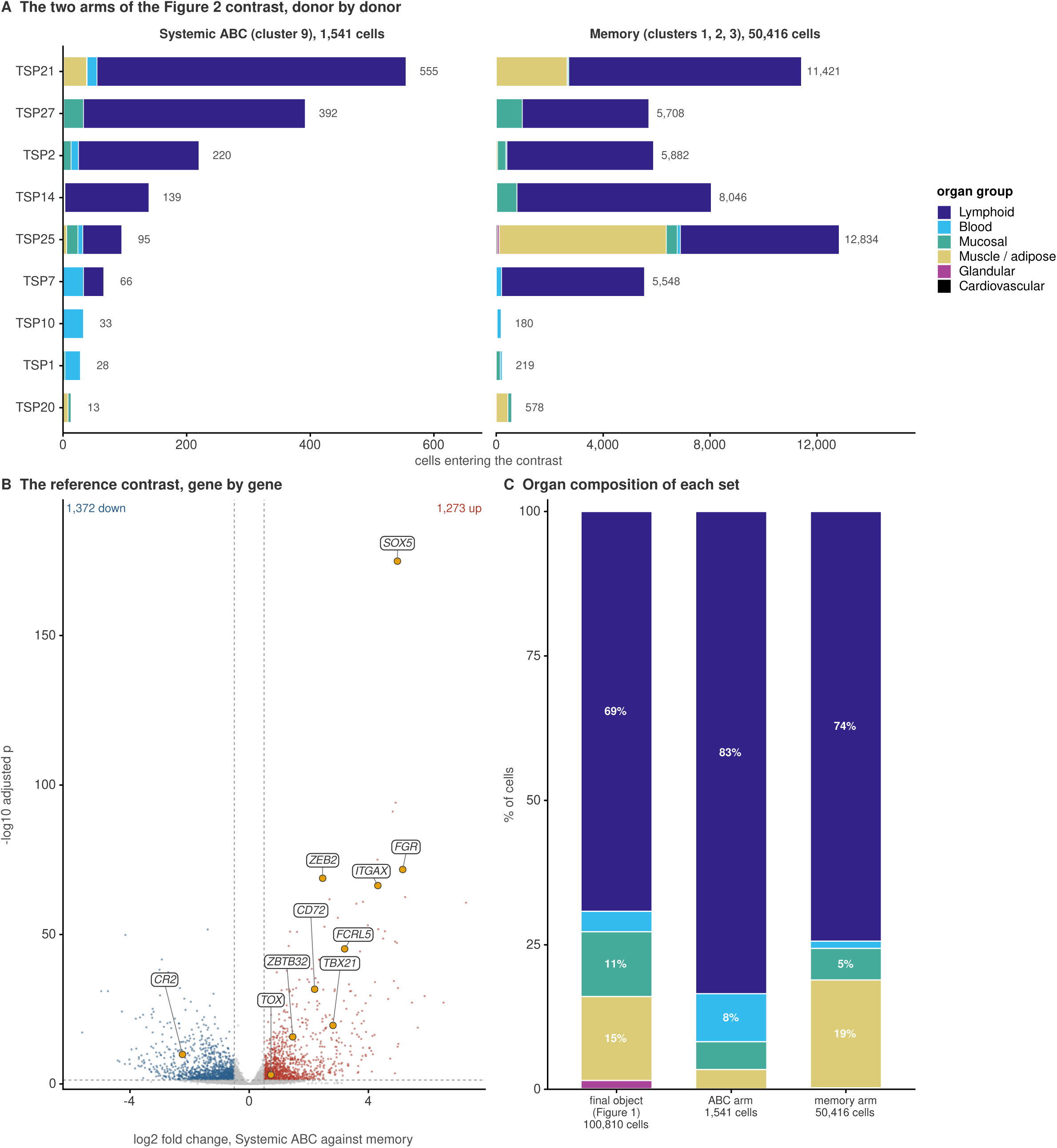
Composition of the Tabula Sapiens reference contrast in **Fig. 2**. (A) Cells of the Systemic ABC arm (cluster 9, 1,541 cells) and memory arm (clusters 1–3, 50,416 cells), split by donor and organ group; seven of the nine donors contribute blood cells to each arm. (B) Volcano plot of the reference contrast (16,085 genes; 1,273 up and 1,372 down at adjusted P < 0.05 and absolute log2 fold change > 0.5). Core genes, *TBX21* and *CR2* are named. (C) Organ-group composition of the 100,810-cell object and of the ABC and memory arms (lymphoid tissues: 69%, 83% and 74%, respectively).

**Supplementary Figure 4.**
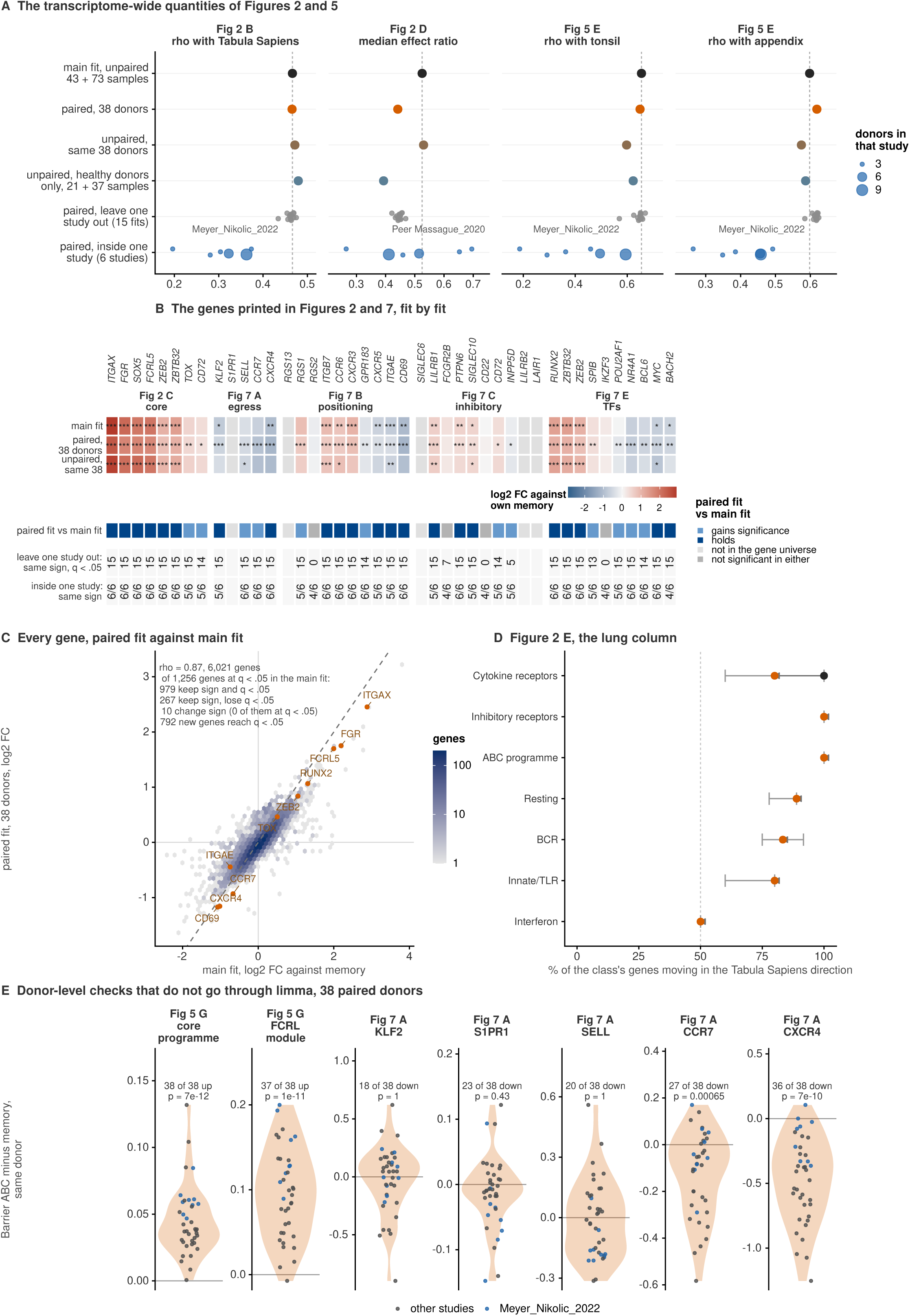
Sensitivity of lung Barrier ABC contrasts to donor pairing and source study. (A) Correlations of the lung Barrier ABC-versus-memory gene effects with Tabula Sapiens, tonsil and appendix, and the median lung-to-atlas effect ratio, under the original unpaired model (43 Barrier ABC and 73 memory samples; 6,264 genes), paired and unpaired models restricted to the 38 donors with both populations, an unpaired model restricted to healthy donors (21 Barrier ABC and 37 memory samples; effect ratio on seven core genes, *ZBTB32* being removed by the expression filter), leave-one-study-out paired fits and fits within individual studies. Point size for within-study fits represents the number of paired donors. (B) Log2 fold changes relative to lung memory for genes highlighted in Figs. 2 and 7 under the original, paired and restricted unpaired fits. Asterisks mark adjusted P < 0.05; annotations below the heat map summarise significance and the consistency of effect direction across study-sensitivity fits. Genes absent from the lung matrix are distinguished from nonsignificant genes in the annotations. (C) Original versus paired log2 fold changes for all shared genes (rho = 0.87; 6,021 genes), with selected genes labelled. (D) Percentage of genes in each Fig. 2E class changing in the Tabula Sapiens direction under the original and paired lung fits; horizontal ranges show leave-one-study-out paired estimates. (E) Within-donor differences between Barrier ABC and memory for the two Fig. 5G scores and five Fig. 7A transcripts in the 38 paired donors. Points are donors, colours distinguish the Meyer_Nikolic_2022 cohort, and printed P values are paired Wilcoxon tests. Pairing preserves the major gene directions but changes some aggregate effect estimates.

**Supplementary Figure 5.**
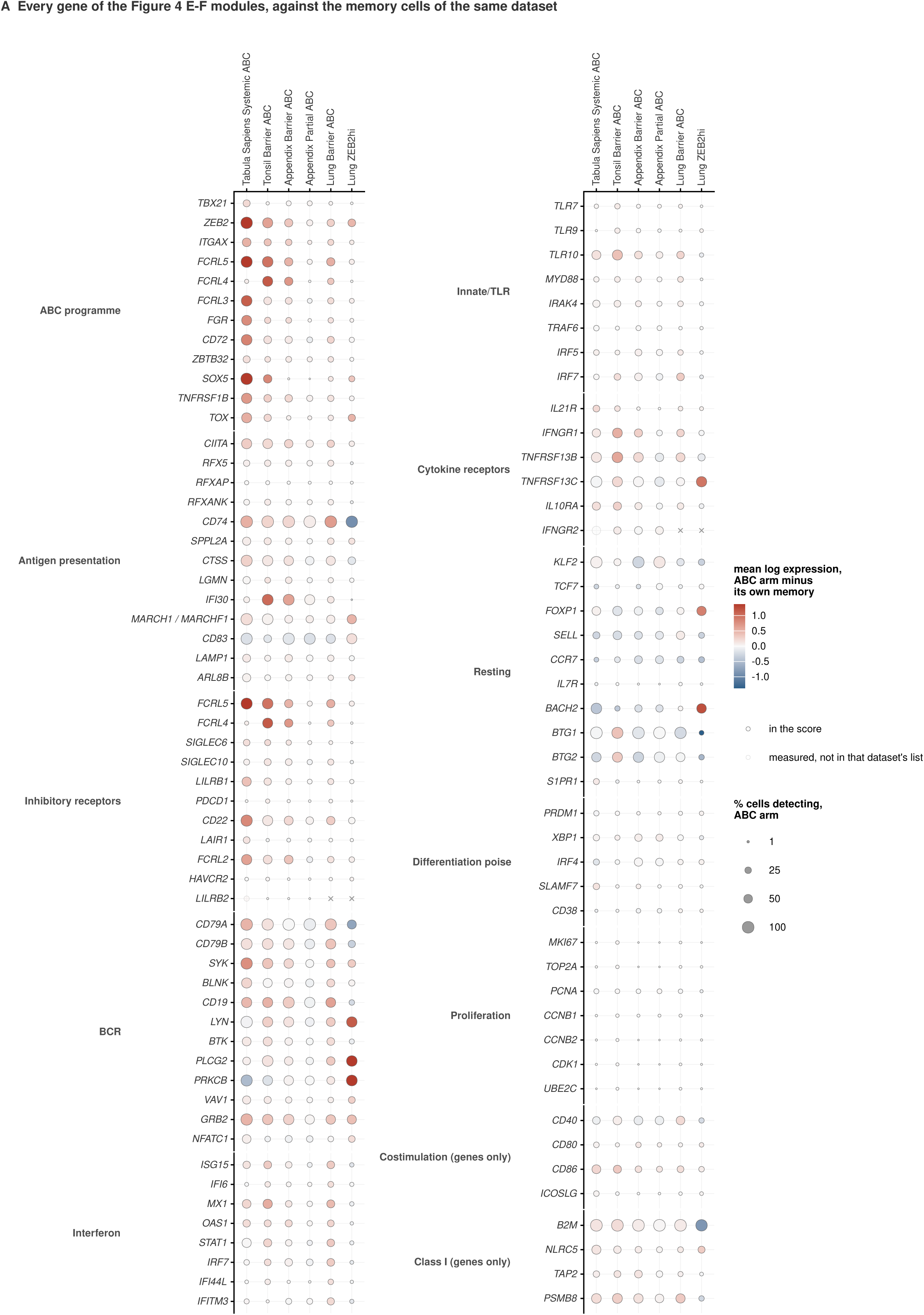
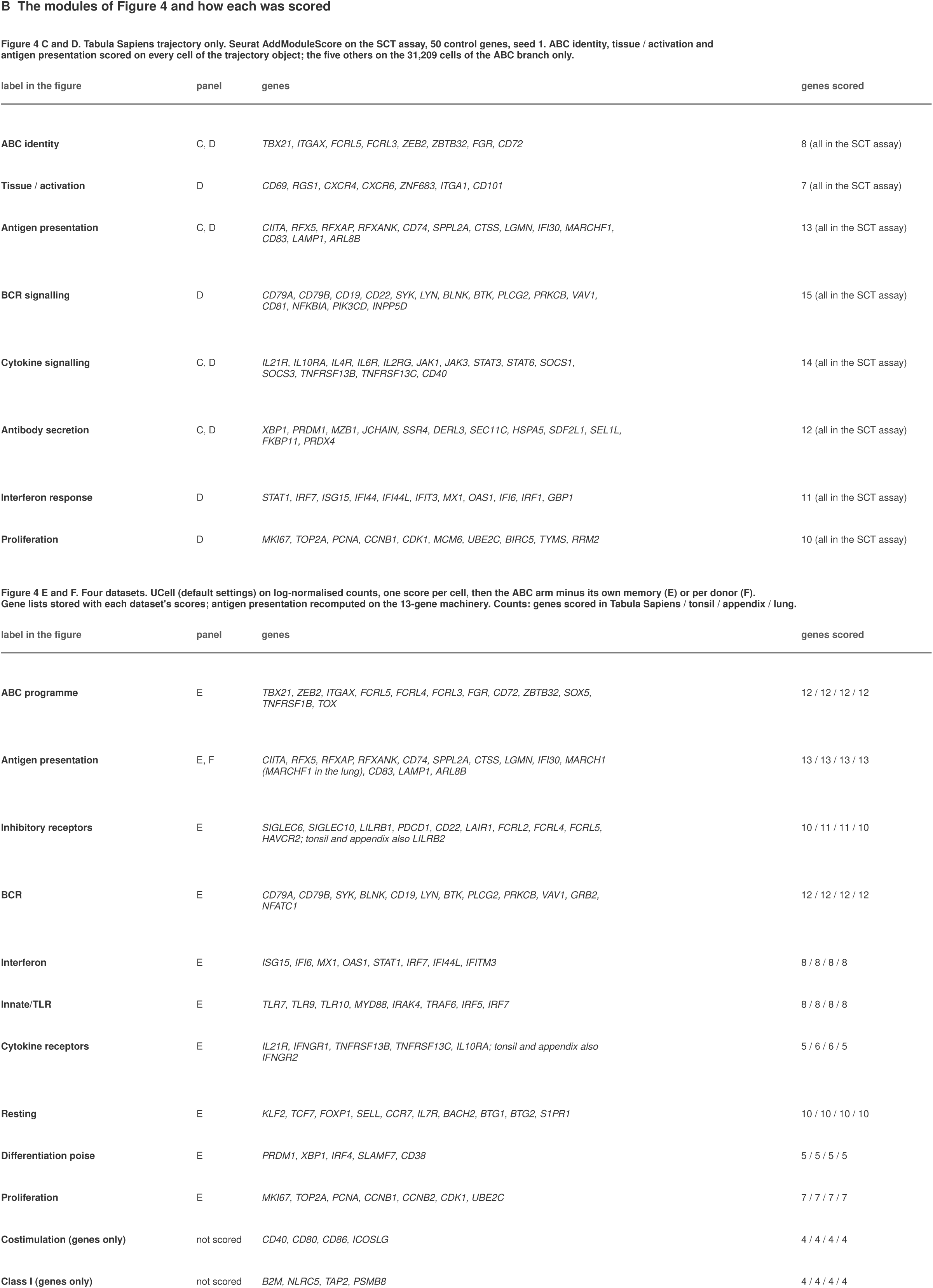
Genes and scoring methods for the Figure 4 modules. (A) Expression of genes displayed in the cross-dataset Fig. 4E,F modules in each ABC population relative to memory cells from the same dataset. Dot area gives the percentage of cells of that population with a detected transcript; colour gives the difference in mean log-expression from local memory. Outlined dots mark genes included in that dataset’s score, faint dots mark genes measured but not included, and crosses mark unavailable genes. (B) Complete gene sets, scoring methods and numbers of genes scored for the Tabula Sapiens trajectory analysis (Fig. 4C,D; Seurat AddModuleScore) and the cross-dataset analysis (Fig. 4E,F; UCell). The ABC-identity and ABC-programme sets contain 8 and 12 genes; the antigen-presentation set is the same 13 genes in both analyses. Costimulation and class I genes are displayed in A but are not separate scored modules.

**Supplementary Figure 6.**
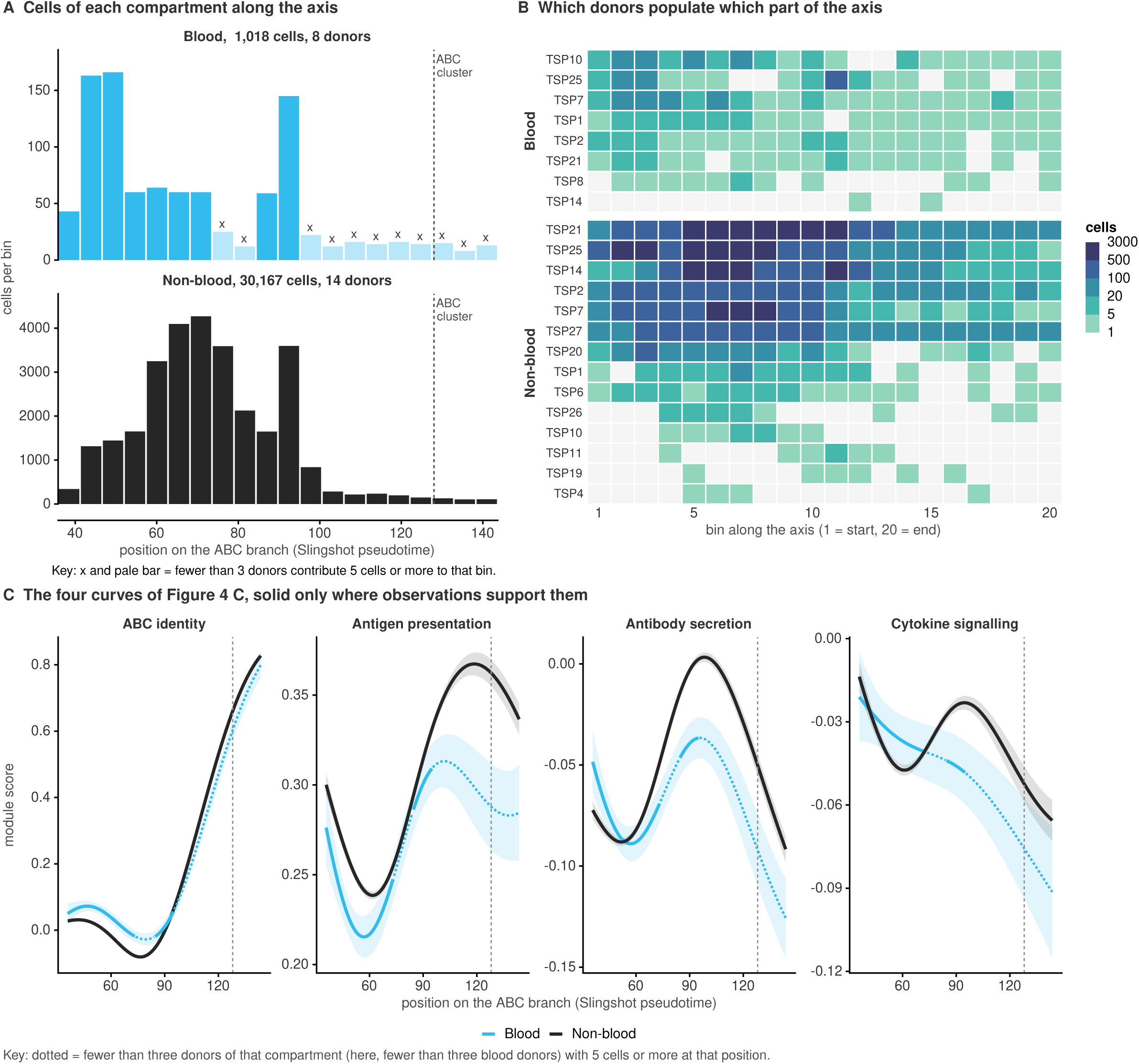
Cell and donor coverage along the inferred ABC branch. (A) Distribution of cells from blood (1,018 cells, eight donors) and pooled non-blood tissues (30,167 cells, 14 donors) across the Tabula Sapiens branch used in Fig. 4C. Pale bars marked with a cross are bins in which fewer than three donors contribute at least five cells. The 24 cardiovascular cells of the 31,209-cell branch are assigned to neither compartment. The vertical line indicates the approximate position of ABC cluster 9. (B) Numbers of cells contributed by each donor in successive bins of the same branch, separated by compartment; unfilled tiles contain no cells. (C) Four fitted Fig. 4C module profiles with 95% confidence bands. The blood curves are dotted where fewer than three donors contribute at least five cells per bin. Beyond pseudotime 95, blood has only 8 to 22 cells and at most two such donors per bin, whereas the ABC cluster lies near position 128; the late part of the blood curves is therefore weakly supported.

**Supplementary Figure 7.**
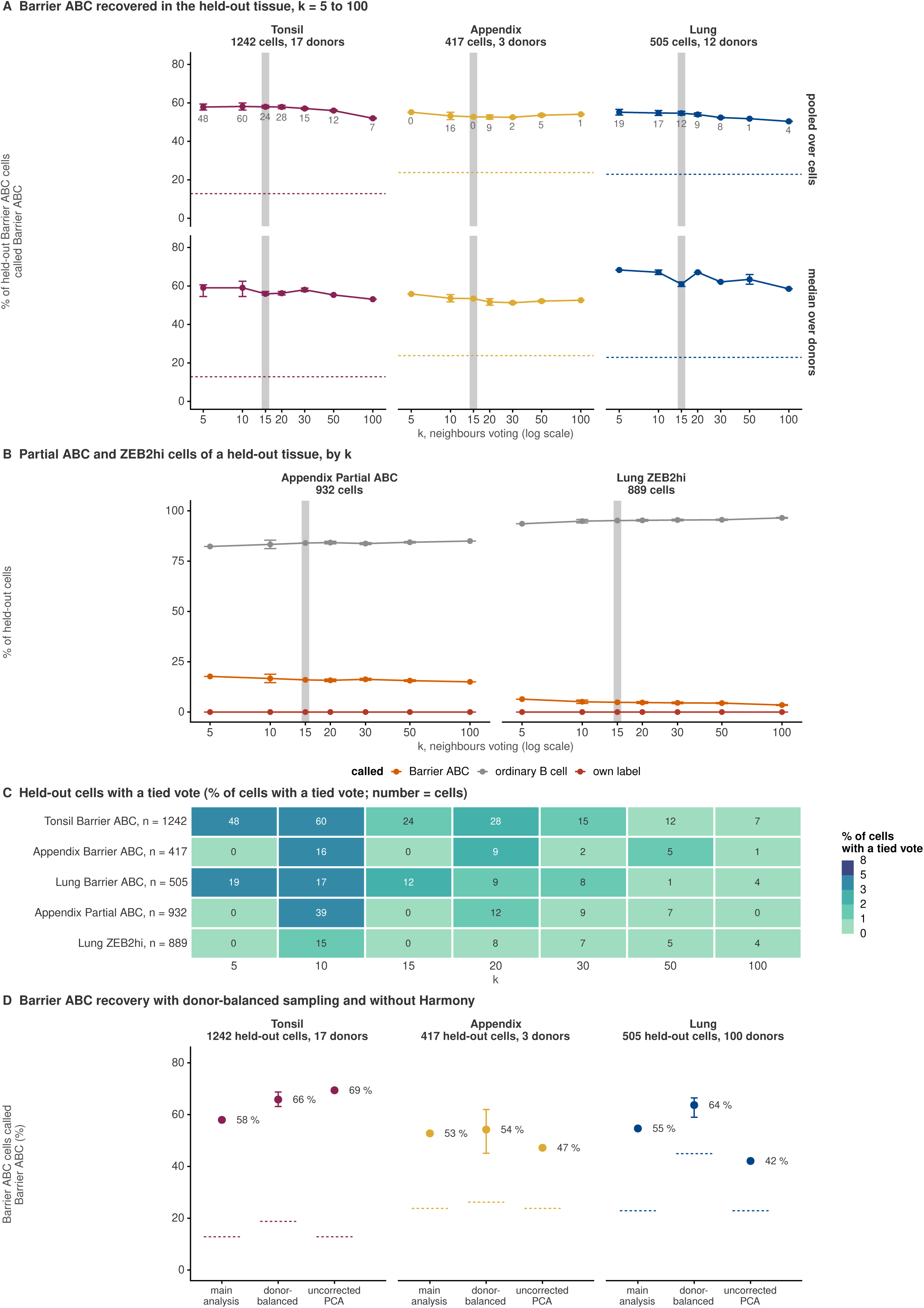
Sensitivity of cross-tissue classification to the number of neighbours, donor sampling and integration. (A) Recovery of the Barrier ABC label when tonsil, appendix or lung is held out, for k = 5–100 nearest neighbours. Upper panels pool tested cells; lower panels show the median across eligible donors. Error bars give the possible range from resolving tied votes differently, dotted horizontal lines give the Barrier ABC label frequency in the training tissues, and grey bands mark k = 15 used in Fig. 5C,D. (B) Predicted Barrier ABC, other B cell or own-state labels for held-out appendix Partial ABC and lung ZEB2hi cells across the same k values. An own-state label is unavailable for both populations because neither state is present in the corresponding training tissues. (C) Percentage of held-out cells with tied votes; numbers in tiles give the corresponding cell counts. (D) Barrier ABC recovery in the main analysis, with donor-balanced sampling (at most 30 cells per donor and class; mean and range of 20 draws) and in the uncorrected principal-component space; dashed lines give the chance reference of each analysis. The classifier and joint embedding are the same as in Fig. 5.

**Supplementary Figure 8.**
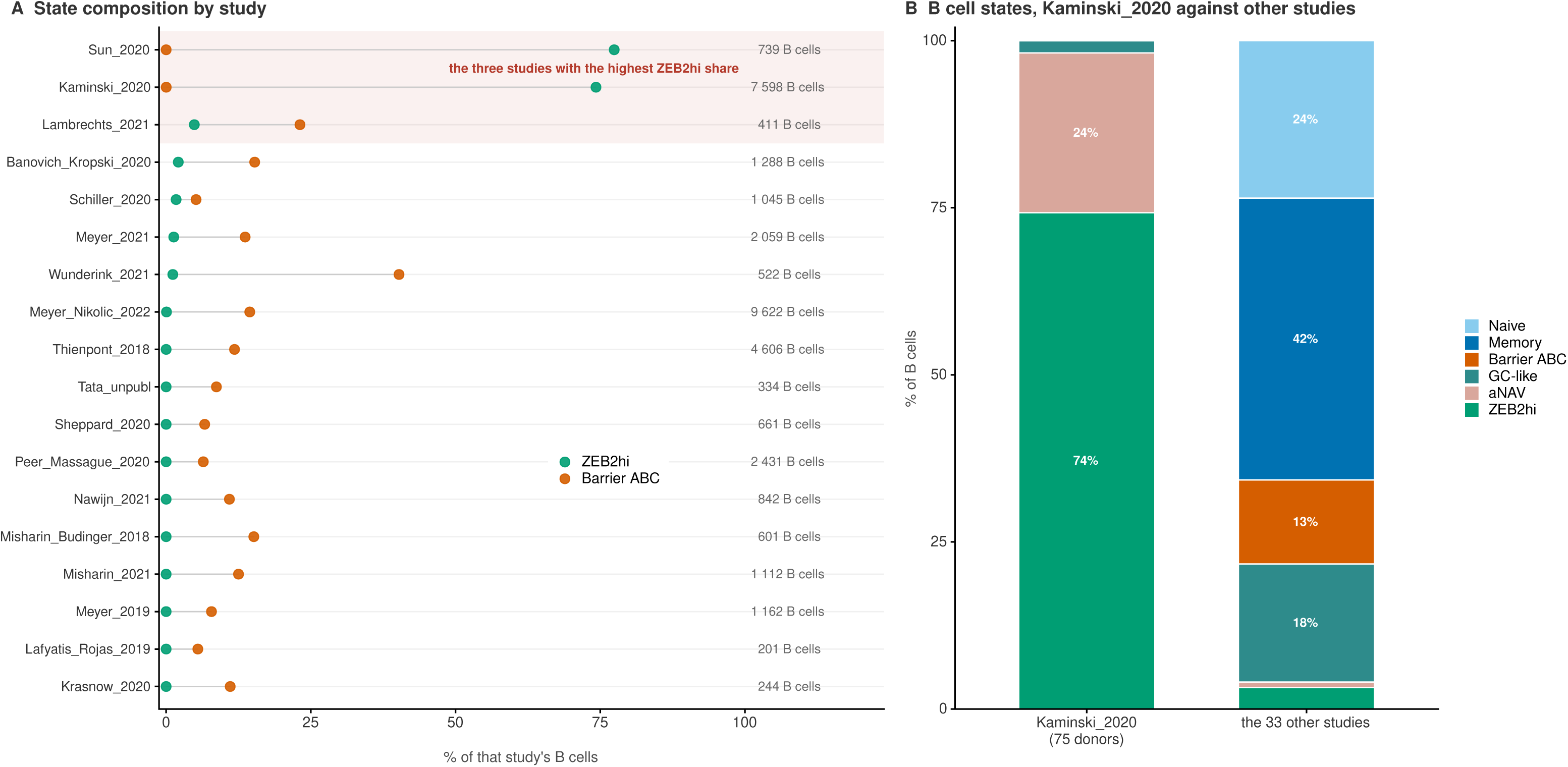
Source-study distribution of the lung ZEB2hi population. (A) Fractions of B cells assigned to ZEB2hi and Barrier ABC in each of the 18 source studies containing at least 200 lung B cells; numbers at right give study cell counts. (B) B cell state composition of Kaminski_2020 (7,598 B cells, 75 donors) compared with the other 33 studies. Kaminski_2020 contains 5,642 of the 6,585 ZEB2hi cells and no annotated memory or naive B cells. Thus, the pooled ZEB2hi-versus-memory comparison is strongly affected by source-study composition. aNAV, activated naive B cells.

**Supplementary Figure 9.**
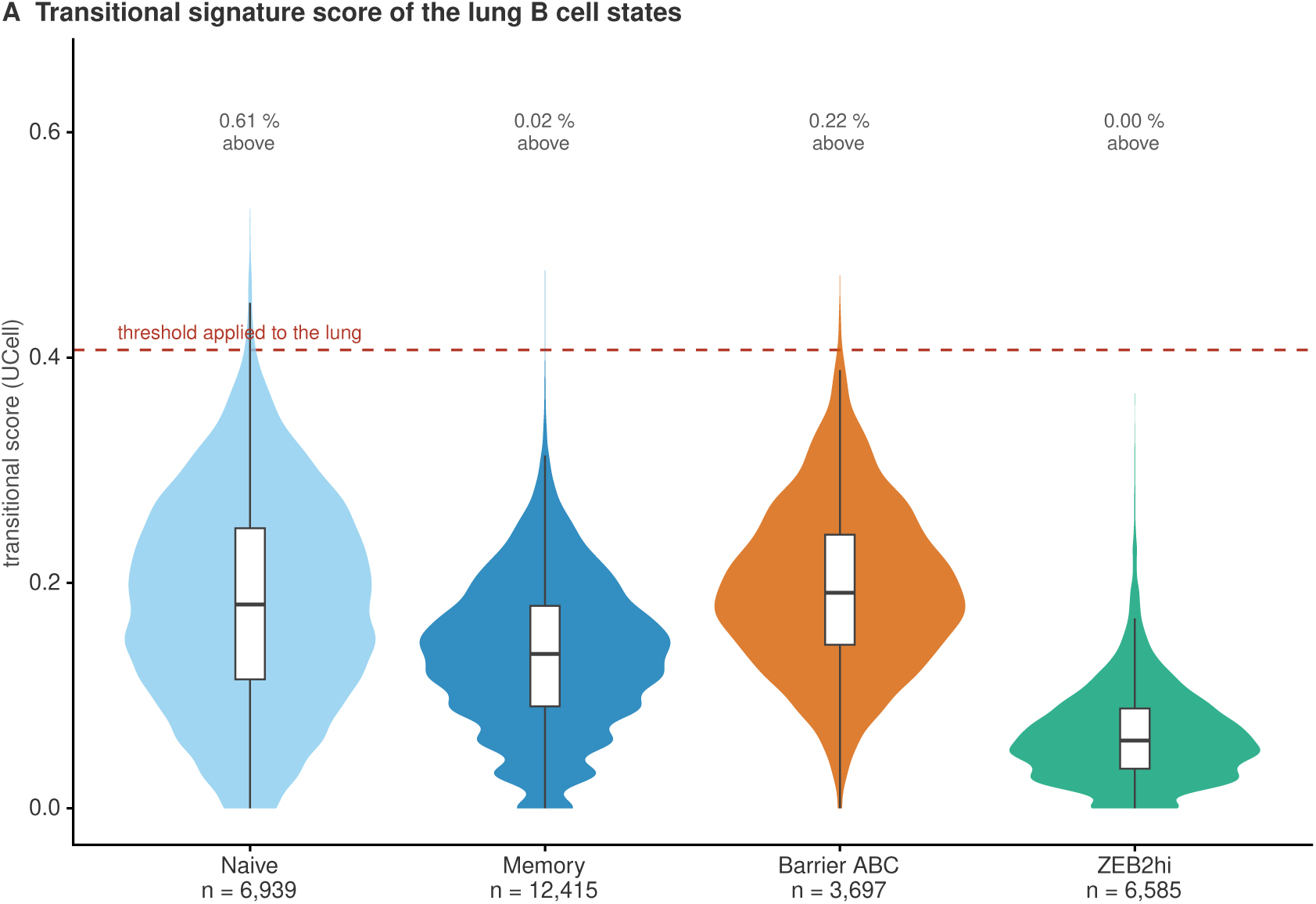
Transitional B cell signature scores in lung populations. (A) UCell scores for a 30-gene transitional B cell signature in four lung B cell states (naive, memory, Barrier ABC and ZEB2hi). Violins show cell-level distributions, internal boxes show medians and interquartile ranges, cell counts are printed below, and percentages above give the fraction exceeding the dashed threshold (0.4068). None of 6,585 ZEB2hi cells exceeded the threshold. The signature was selected using bone-marrow transitional versus naive cells in the Domínguez Conde et al. reference; among retained reference cells outside bone marrow, it separated 61 transitional from 12,691 naive cells with AUC 0.906, and 0.95% of naive cells exceeded the threshold. These reference values are not held-out performance estimates.

**Supplementary Figure 10.**
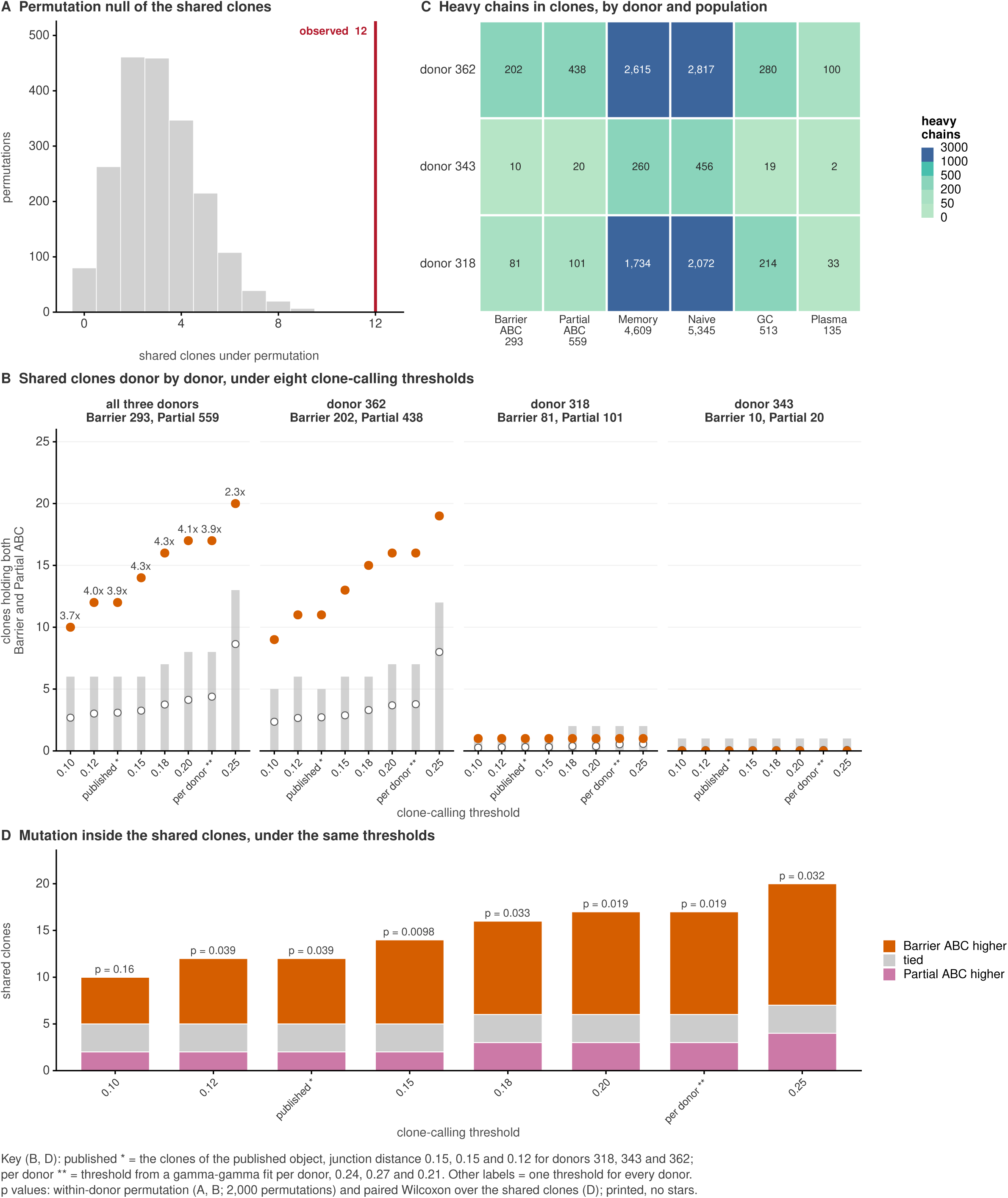
Donor contribution and threshold sensitivity of appendix clonal overlap. (A) Null distribution of clones containing both Barrier ABC and Partial ABC cells after 2,000 permutations of state labels within donor. The red line shows the 12 observed shared clones, versus a null mean of 3.09 (one-sided empirical P = 0.0005). (B) Observed and permutation-expected shared-clone counts across eight clone-calling thresholds, for all donors combined and each donor separately. Under the primary threshold, donor 362 contributes 11 of the 12 shared clones (11 versus 2.7 expected within that donor, P = 0.0005), donor 318 contributes one and donor 343 none. (C) Recovered heavy-chain counts in six displayed cell populations by donor (11,454 sequences); the permutation pool also included MZ-like cells that are not plotted. (D) Numbers of shared clones in which mean V-region mutation frequency is higher in Barrier ABC, higher in Partial ABC or tied, across the same thresholds. Printed P values are paired Wilcoxon tests using clones as units; at the strictest threshold, 0.10, P = 0.16.

**Supplementary Figure 11.**
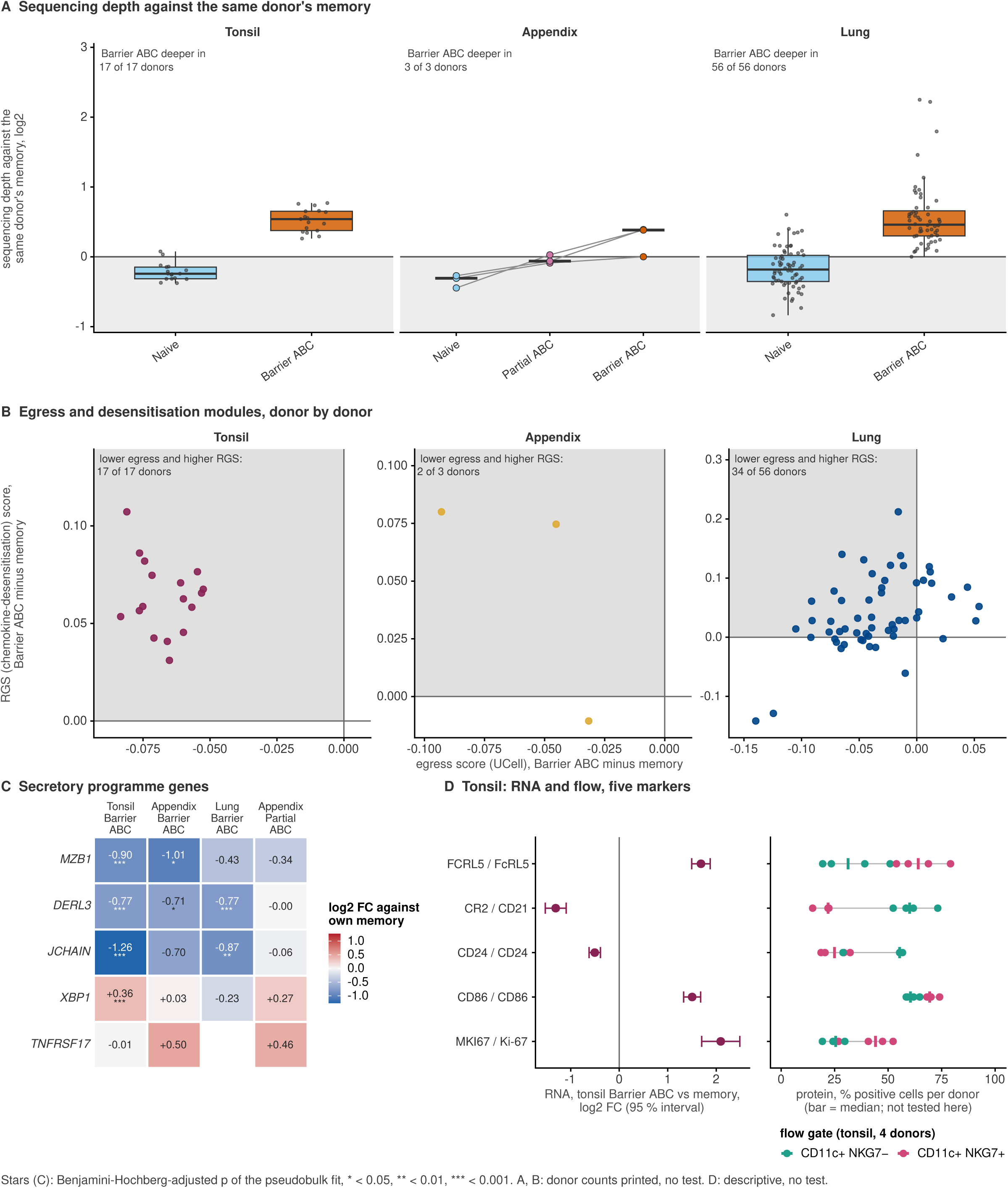
Sequencing depth, positioning-related scores and secretory transcripts in tissue ABC populations. (A) Median RNA counts per cell in each donor-state group, expressed as a log2 ratio to the same donor’s memory population. Points are donors with at least ten cells per group; boxes summarise donors and zero marks equal depth. Barrier ABC cells have higher depth than memory in all eligible tonsil, appendix and lung donors. (B) Per-donor difference between Barrier ABC and memory B cells in a five-gene egress UCell score and a three-gene RGS (chemokine-desensitisation) UCell score. The shaded quadrant and the printed fractions count donors whose Barrier ABC cells have both a lower egress score and a higher RGS score (17/17 tonsil, 2/3 appendix and 34/56 lung); no test is shown. (C) Pseudobulk log2 fold changes relative to local memory for five secretory-associated genes across the indicated ABC populations. Colours and numbers give effect sizes, and asterisks indicate adjusted significance. (D) Tonsil RNA and protein for five markers: log2 fold change of Barrier ABC against memory B cells with 95% intervals (left), and percentage of positive cells per donor in the two CD11c+ flow gates, with medians (right; four donors, descriptive).

**Supplementary Figure 12.**
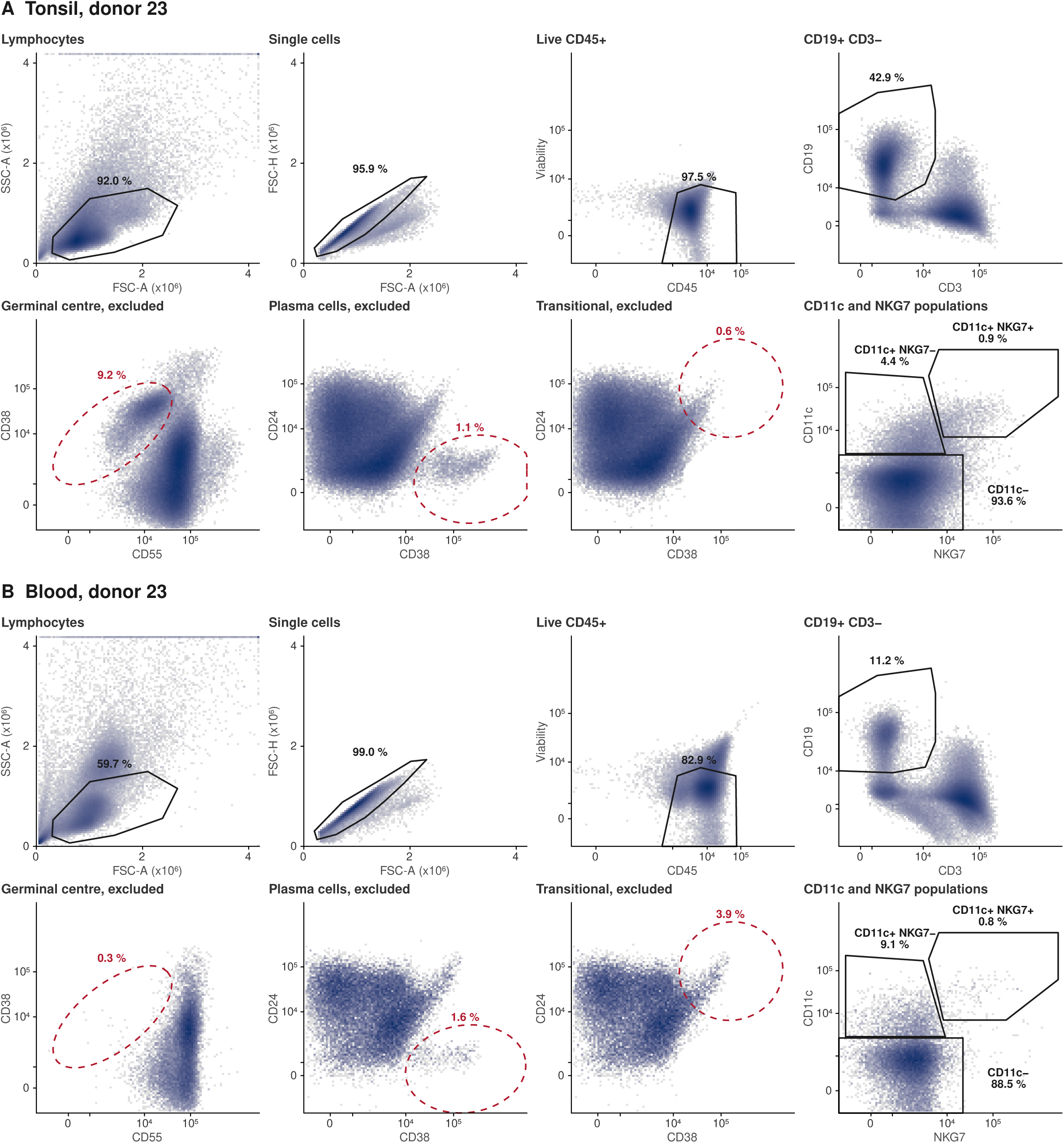
Gating of CD11c and NKG7 B cell populations in paired blood and tonsil. Representative tonsil (A) and blood (B) samples from donor 23. The sequence shows lymphocyte and singlet gates, viable CD45+ cells, CD19+ CD3− B cells, exclusion of germinal-centre, plasma and transitional populations, and the final CD11c-by-NKG7 gates used in Fig. 8. Red dashed regions denote excluded cells; percentages refer to the immediate parent gate. The same hierarchy was applied to the paired tissues.

**Supplementary Figure 13.**
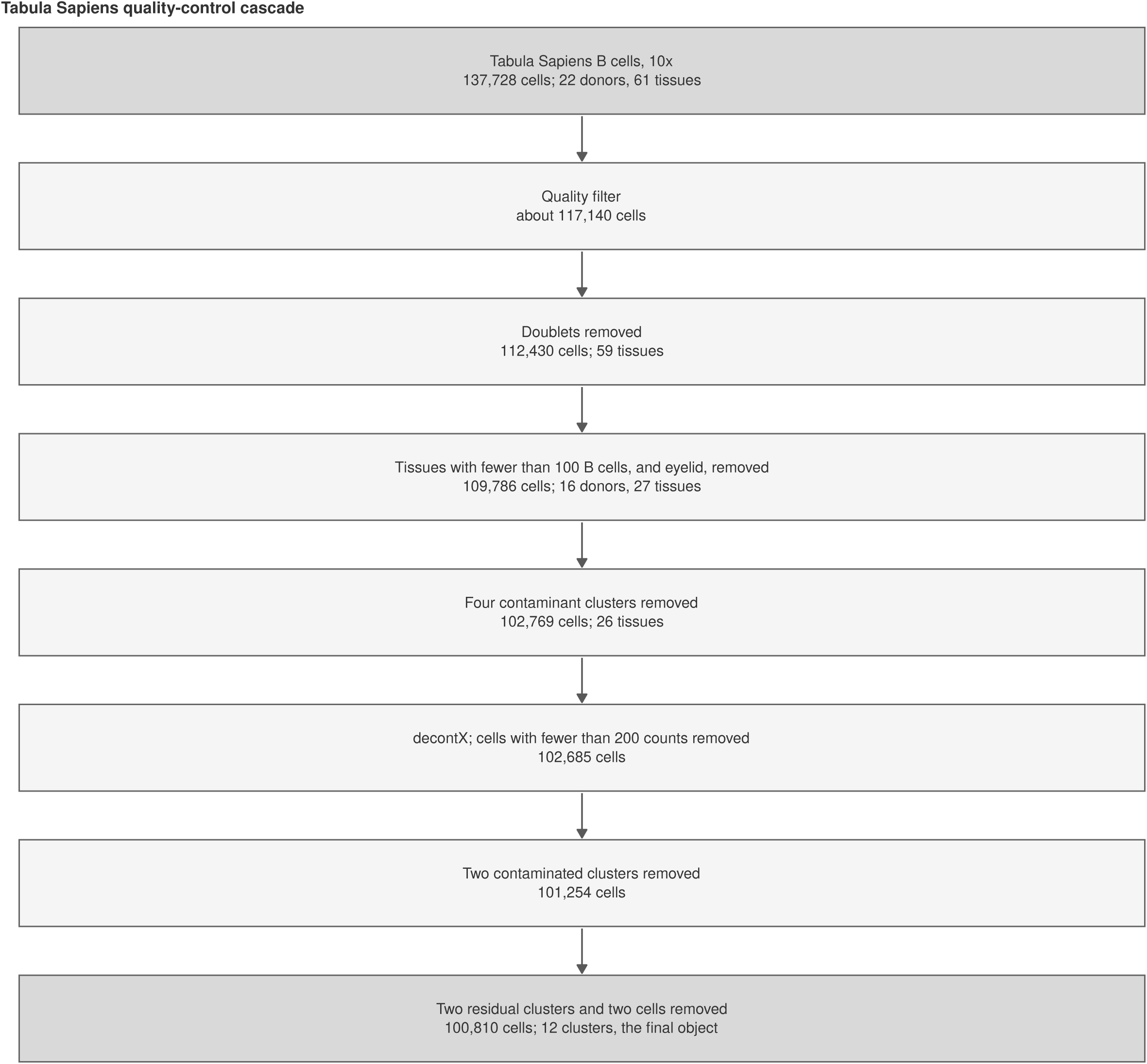
Quality-control cascade of the Tabula Sapiens B cell object. Numbers of cells, donors and tissues remaining after each filtering step, from the 137,728 B and plasma cells profiled with 10x to the final object of 100,810 cells in 12 clusters. The count after the quality filter is approximate; each step is described in Methods.

## Notes

### Competing Interest Statement

The authors have declared no competing interest.

## References

Amara, K., Clay, E., Yeo, L., et al. (2017). B cells expressing the IgA receptor FcRL4 participate in the autoimmune response in patients with rheumatoid arthritis. Journal of Autoimmunity, 81, 34–43. 10.1016/j.jaut.2017.03.004

Andreatta, M., & Carmona, S. J. (2021). UCell: Robust and scalable single-cell gene signature scoring. Computational and Structural Biotechnology Journal, 19, 3796–3798. 10.1016/j.csbj.2021.06.043

Bais, A. S., & Kostka, D. (2020). scds: Computational annotation of doublets in single-cell RNA sequencing data. Bioinformatics, 36(4), 1150–1158. 10.1093/bioinformatics/btz698

Becht, E., McInnes, L., Healy, J., et al. (2019). Dimensionality reduction for visualizing single-cell data using UMAP. Nature Biotechnology, 37(1), 38–44. 10.1038/nbt.4314

Cancro, M. P. (2020). Age-associated B cells. Annual Review of Immunology, 38, 315–340. 10.1146/annurev-immunol-092419-031130

Choudhary, S., & Satija, R. (2022). Comparison and evaluation of statistical error models for scRNA-seq. Genome Biology, 23(1), 27. 10.1186/s13059-021-02584-9

Courey-Ghaouzi, A.-D., Kleberg, L., Mousavian, Z., et al. (2026). Expression patterns of CD24 and CD27 resolve the origins and gradual differentiation of CD11c+ atypical memory B-cells after malaria infection. The EMBO Journal, 45(21), 7468–7488. 10.1038/s44318-026-00941-7

Dai, D., Gu, S., Han, X., et al. (2024). The transcription factor ZEB2 drives the formation of age-associated B cells. Science, 383(6681), 413–421. 10.1126/science.adf8531

de Campos-Mata, L., Sun, Y., Du, L., et al. (2026). High-resolution single-cell atlas of the human B cell compartment and immune microenvironment across tissues [Preprint]. bioRxiv. 10.64898/2026.05.05.722858

Domínguez Conde, C., Xu, C., Jarvis, L. B., et al. (2022). Cross-tissue immune cell analysis reveals tissue-specific features in humans. Science, 376(6594), eabl5197. 10.1126/science.abl5197

Ehrhardt, G. R. A., Davis, R. S., Hsu, J. T., et al. (2003). The inhibitory potential of Fc receptor homolog 4 on memory B cells. Proceedings of the National Academy of Sciences, 100(23), 13489–13494. 10.1073/pnas.1935944100

Ehrhardt, G. R. A., Hijikata, A., Kitamura, H., et al. (2008). Discriminating gene expression profiles of memory B cell subpopulations. Journal of Experimental Medicine, 205(8), 1807–1817. 10.1084/jem.20072682

Ehrhardt, G. R. A., Hsu, J. T., Gartland, L., et al. (2005). Expression of the immunoregulatory molecule FcRH4 defines a distinctive tissue-based population of memory B cells. Journal of Experimental Medicine, 202(6), 783–791. 10.1084/jem.20050879

Falini, B., Tiacci, E., Pucciarini, A., et al. (2003). Expression of the IRTA1 receptor identifies intraepithelial and subepithelial marginal zone B cells of the mucosa-associated lymphoid tissue (MALT). Blood, 102(10), 3684–3692. 10.1182/blood-2003-03-0750

Finak, G., Jiang, W., & Gottardo, R. (2018). CytoML for cross-platform cytometry data sharing. Cytometry Part A, 93(12), 1189–1196. 10.1002/cyto.a.23663

Gao, X., & Cockburn, I. A. (2022). The development and function of CD11c+ atypical B cells - insights from single cell analysis. Frontiers in Immunology, 13, 979060. 10.3389/fimmu.2022.979060

Gao, X., Shen, Q., Roco, J. A., et al. (2024). Zeb2 drives the formation of CD11c+ atypical B cells to sustain germinal centers that control persistent infection. Science Immunology, 9(93), eadj4748. 10.1126/sciimmunol.adj4748

Germain, P.-L., Lun, A., Garcia Meixide, C., Macnair, W., & Robinson, M. D. (2022). Doublet identification in single-cell sequencing data using scDblFinder (Version 2). F1000Research, 10, 979. 10.12688/f1000research.73600.2

Gjertsson, I., McGrath, S., Grimstad, K., et al. (2022). A close-up on the expanding landscape of CD21-/low B cells in humans. Clinical and Experimental Immunology, 210(3), 217–229. 10.1093/cei/uxac103

Glass, D. R., Tsai, A. G., Oliveria, J. P., et al. (2020). An integrated multi-omic single-cell atlas of human B cell identity. Immunity, 53(1), 217–232.e5. 10.1016/j.immuni.2020.06.013

Gupta, N. T., Adams, K. D., Briggs, A. W., et al. (2017). Hierarchical clustering can identify B cell clones with high confidence in Ig repertoire sequencing data. Journal of Immunology, 198(6), 2489–2499. 10.4049/jimmunol.1601850

Gupta, N. T., Vander Heiden, J. A., Uduman, M., et al. (2015). Change-O: A toolkit for analyzing large-scale B cell immunoglobulin repertoire sequencing data. Bioinformatics, 31(20), 3356–3358. 10.1093/bioinformatics/btv359

Haacke, E. A., Bootsma, H., Spijkervet, F. K. L., et al. (2017). FcRL4+ B-cells in salivary glands of primary Sjögren’s syndrome patients. Journal of Autoimmunity, 81, 90–98. 10.1016/j.jaut.2017.03.012

Haga, C. L., Ehrhardt, G. R. A., Boohaker, R. J., et al. (2007). Fc receptor-like 5 inhibits B cell activation via SHP-1 tyrosine phosphatase recruitment. Proceedings of the National Academy of Sciences, 104(23), 9770–9775. 10.1073/pnas.0703354104

Han, S.-B., Moratz, C., Huang, N.-N., et al. (2005). Rgs1 and Gnai2 regulate the entrance of B lymphocytes into lymph nodes and B cell motility within lymph node follicles. Immunity, 22(3), 343–354. 10.1016/j.immuni.2005.01.017

Hao, Y., Hao, S., Andersen-Nissen, E., et al. (2021). Integrated analysis of multimodal single-cell data. Cell, 184(13), 3573–3587.e29. 10.1016/j.cell.2021.04.048

Hao, Y., O’Neill, P., Naradikian, M. S., et al. (2011). A B-cell subset uniquely responsive to innate stimuli accumulates in aged mice. Blood, 118(5), 1294–1304. 10.1182/blood-2011-01-330530

Hao, Y., Stuart, T., Kowalski, M. H., et al. (2024). Dictionary learning for integrative, multimodal and scalable single-cell analysis. Nature Biotechnology, 42(2), 293–304. 10.1038/s41587-023-01767-y

Hoehn, K. B., Pybus, O. G., & Kleinstein, S. H. (2022). Phylogenetic analysis of migration, differentiation, and class switching in B cells. PLOS Computational Biology, 18(4), e1009885. 10.1371/journal.pcbi.1009885

Hoehn, K. B., Vander Heiden, J. A., Zhou, J. Q., et al. (2019). Repertoire-wide phylogenetic models of B cell molecular evolution reveal evolutionary signatures of aging and vaccination. Proceedings of the National Academy of Sciences, 116(45), 22664–22672. 10.1073/pnas.1906020116

Holla, P., Dizon, B., Ambegaonkar, A. A., et al. (2021). Shared transcriptional profiles of atypical B cells suggest common drivers of expansion and function in malaria, HIV, and autoimmunity. Science Advances, 7(22), eabg8384. 10.1126/sciadv.abg8384

Hopp, C. S., Skinner, J., Anzick, S. L., et al. (2022). Atypical B cells up-regulate costimulatory molecules during malaria and secrete antibodies with T follicular helper cell support. Science Immunology, 7(71), eabn1250. 10.1126/sciimmunol.abn1250

Jenks, S. A., Cashman, K. S., Zumaquero, E., et al. (2018). Distinct effector B cells induced by unregulated Toll-like receptor 7 contribute to pathogenic responses in systemic lupus erythematosus. Immunity, 49(4), 725–739.e6. 10.1016/j.immuni.2018.08.015

Johnson, J. L., Rosenthal, R. L., Knox, J. J., et al. (2020). The transcription factor T-bet resolves memory B cell subsets with distinct tissue distributions and antibody specificities in mice and humans. Immunity, 52(5), 842–855.e6. 10.1016/j.immuni.2020.03.020

Kleberg, L., Courey-Ghaouzi, A.-D., Lautenbach, M. J., et al. (2024). Regulation of B-cell function and expression of CD11c, T-bet, and FcRL5 in response to different activation signals. European Journal of Immunology, 54(8), e2350736. 10.1002/eji.202350736

Korsunsky, I., Millard, N., Fan, J., et al. (2019). Fast, sensitive and accurate integration of single-cell data with Harmony. Nature Methods, 16(12), 1289–1296. 10.1038/s41592-019-0619-0

Krause, R., Ogongo, P., Tezera, L., et al. (2024). B cell heterogeneity in human tuberculosis highlights compartment-specific phenotype and functional roles. Communications Biology, 7(1), 584. 10.1038/s42003-024-06282-7

Kuznetsova, A., Brockhoff, P. B., & Christensen, R. H. B. (2017). lmerTest package: Tests in linear mixed effects models. Journal of Statistical Software, 82(13). 10.18637/jss.v082.i13

Law, C. W., Chen, Y., Shi, W., et al. (2014). voom: Precision weights unlock linear model analysis tools for RNA-seq read counts. Genome Biology, 15(2), R29. 10.1186/gb-2014-15-2-r29

Li, H., Dement-Brown, J., Liao, P.-J., Mazo, I., Mills, F., Kraus, Z., Fitzsimmons, S., & Tolnay, M. (2020). Fc receptor-like 4 and 5 define human atypical memory B cells. International Immunology, 32(12), 755–770. 10.1093/intimm/dxaa053

Liu, Y., Bezverbnaya, K., Zhao, T., et al. (2015). Involvement of the HCK and FGR src-family kinases in FCRL4-mediated immune regulation. Journal of Immunology, 194(12), 5851–5860. 10.4049/jimmunol.1401533

Liu, Y., McDaniel, J. R., Khan, S., et al. (2018). Antibodies encoded by FCRL4-bearing memory B cells preferentially recognize commensal microbial antigens. Journal of Immunology, 200(12), 3962–3969. 10.4049/jimmunol.1701549

Love, M. I., Huber, W., & Anders, S. (2014). Moderated estimation of fold change and dispersion for RNA-seq data with DESeq2. Genome Biology, 15(12), 550. 10.1186/s13059-014-0550-8

Lun, A. T. L., McCarthy, D. J., & Marioni, J. C. (2016). A step-by-step workflow for low-level analysis of single-cell RNA-seq data with Bioconductor (Version 2). F1000Research, 5, 2122. 10.12688/f1000research.9501.2

Massoni-Badosa, R., Aguilar-Fernández, S., Nieto, J. C., et al. (2024). An atlas of cells in the human tonsil. Immunity, 57(2), 379–399.e18. 10.1016/j.immuni.2024.01.006

McGrath, S., Grimstad, K., Thorarinsdottir, K., et al. (2024). Correlation of professional antigen-presenting Tbet+CD11c+ B cells with bone destruction in untreated rheumatoid arthritis. Arthritis & Rheumatology, 76(8), 1263–1277. 10.1002/art.42857

Moir, S., Ho, J., Malaspina, A., et al. (2008). Evidence for HIV-associated B cell exhaustion in a dysfunctional memory B cell compartment in HIV-infected viremic individuals. Journal of Experimental Medicine, 205(8), 1797–1805. 10.1084/jem.20072683

Montorsi, L., Pitcher, M. J., Zhao, Y., Dionisi, C., Demonti, A., Tull, T. J., Dhami, P., Ellis, R. J., Bishop, C., Sanderson, J., Jain, S., D’Cruz, D., Gibbons, D. L., Winkler, T., Bemark, M., Ciccarelli, F. D., & Spencer, J. (2024). Double-negative B cells and DNASE1L3 colocalise with microbiota in gut-associated lymphoid tissue. Nature Communications, 15(1), 4051. 10.1038/s41467-024-48267-4

Moratz, C., Kang, V. H., Druey, K. M., et al. (2000). Regulator of G protein signaling 1 (RGS1) markedly impairs Giα signaling responses of B lymphocytes. Journal of Immunology, 164(4), 1829–1838. 10.4049/jimmunol.164.4.1829

Nishida, M., Otsuka, K., Nagao, R., et al. (2026). Tissue-specific expansion of age-associated B cells via IFN-γ and IL-21 within salivary glands in Sjögren disease. Journal of Immunology Research, 2026(1), e4221251. 10.1155/jimr/4221251

Obeng-Adjei, N., Portugal, S., Holla, P., et al. (2017). Malaria-induced interferon-γ drives the expansion of Tbethi atypical memory B cells. PLOS Pathogens, 13(9), e1006576. 10.1371/journal.ppat.1006576

Phalke, S., Aviszus, K., Rubtsova, K., et al. (2020). Age-associated B cells appear in patients with granulomatous lung diseases. American Journal of Respiratory and Critical Care Medicine, 202(7), 1013–1023. 10.1164/rccm.201911-2151OC

Pitcher, M. J., Sun, X., Dionisi, C., et al. (2026). Atlas of human gut-associated lymphoid tissue reveals immunomodulatory interactions of B cells. Science Immunology, 11(120), eady8948. 10.1126/sciimmunol.ady8948

Portugal, S., Tipton, C. M., Sohn, H., et al. (2015). Malaria-associated atypical memory B cells exhibit markedly reduced B cell receptor signaling and effector function. eLife, 4, e07218. 10.7554/eLife.07218

Quake, S. R., & The Tabula Sapiens Consortium. (2024). Tabula Sapiens reveals transcription factor expression, senescence effects, and sex-specific features in cell types from 28 human organs and tissues [Preprint]. bioRxiv. 10.1101/2024.12.03.626516

Rakhmanov, M., Keller, B., Gutenberger, S., et al. (2009). Circulating CD21low B cells in common variable immunodeficiency resemble tissue homing, innate-like B cells. Proceedings of the National Academy of Sciences, 106(32), 13451–13456. 10.1073/pnas.0901984106

Reyes, R. A., Batugedara, G., Dutta, P., et al. (2023). Atypical B cells consist of subsets with distinct functional profiles. iScience, 26(12), 108496. 10.1016/j.isci.2023.108496

Ritchie, M. E., Phipson, B., Wu, D., et al. (2015). limma powers differential expression analyses for RNA-sequencing and microarray studies. Nucleic Acids Research, 43(7), e47. 10.1093/nar/gkv007

Robinson, M. D., McCarthy, D. J., & Smyth, G. K. (2010). edgeR: A Bioconductor package for differential expression analysis of digital gene expression data. Bioinformatics, 26(1), 139–140. 10.1093/bioinformatics/btp616

Robinson, M. D., & Oshlack, A. (2010). A scaling normalization method for differential expression analysis of RNA-seq data. Genome Biology, 11(3), R25. 10.1186/gb-2010-11-3-r25

Rubtsov, A. V., Rubtsova, K., Fischer, A., et al. (2011). Toll-like receptor 7 (TLR7)–driven accumulation of a novel CD11c+ B-cell population is important for the development of autoimmunity. Blood, 118(5), 1305–1315. 10.1182/blood-2011-01-331462

Sikkema, L., Ramírez-Suástegui, C., Strobl, D. C., et al. (2023). An integrated cell atlas of the lung in health and disease. Nature Medicine, 29(6), 1563–1577. 10.1038/s41591-023-02327-2

Sohn, H. W., Krueger, P. D., Davis, R. S., et al. (2011). FcRL4 acts as an adaptive to innate molecular switch dampening BCR signaling and enhancing TLR signaling. Blood, 118(24), 6332–6341. 10.1182/blood-2011-05-353102

Song, L., Cohen, D., Ouyang, Z., et al. (2021). TRUST4: Immune repertoire reconstruction from bulk and single-cell RNA-seq data. Nature Methods, 18(6), 627–630. 10.1038/s41592-021-01142-2

Steuten, J., Bos, A. V., Kuijper, L. H., et al. (2023). Distinct dynamics of antigen-specific induction and differentiation of different CD11c+Tbet+ B-cell subsets. Journal of Allergy and Clinical Immunology, 152(3), 689–699.e6. 10.1016/j.jaci.2023.02.020

Stoeckius, M., Zheng, S., Houck-Loomis, B., et al. (2018). Cell Hashing with barcoded antibodies enables multiplexing and doublet detection for single cell genomics. Genome Biology, 19(1), 224. 10.1186/s13059-018-1603-1

Street, K., Risso, D., Fletcher, R. B., et al. (2018). Slingshot: Cell lineage and pseudotime inference for single-cell transcriptomics. BMC Genomics, 19(1), 477. 10.1186/s12864-018-4772-0

Sutton, H. J., Aye, R., Idris, A. H., et al. (2021). Atypical B cells are part of an alternative lineage of B cells that participates in responses to vaccination and infection in humans. Cell Reports, 34(6), 108684. 10.1016/j.celrep.2020.108684

The Tabula Sapiens Consortium. (2022). The Tabula Sapiens: A multiple-organ, single-cell transcriptomic atlas of humans. Science, 376(6594), eabl4896. 10.1126/science.abl4896

Thorarinsdottir, K., Camponeschi, A., Jonsson, C., et al. (2019). CD21−/low B cells associate with joint damage in rheumatoid arthritis patients. Scandinavian Journal of Immunology, 90(2), e12792. 10.1111/sji.12792

Tirosh, I., Izar, B., Prakadan, S. M., et al. (2016). Dissecting the multicellular ecosystem of metastatic melanoma by single-cell RNA-seq. Science, 352(6282), 189–196. 10.1126/science.aad0501

Verstappen, G. M., Ice, J. A., Bootsma, H., et al. (2020). Gene expression profiling of epithelium-associated FcRL4+ B cells in primary Sjögren’s syndrome reveals a pathogenic signature. Journal of Autoimmunity, 109, 102439. 10.1016/j.jaut.2020.102439

Weisel, N. M., Weisel, F. J., Farber, D. L., et al. (2020). Comprehensive analyses of B-cell compartments across the human body reveal novel subsets and a gut-resident memory phenotype. Blood, 136(24), 2774–2785. 10.1182/blood.2019002782

Weiss, G. E., Crompton, P. D., Li, S., et al. (2009). Atypical memory B cells are greatly expanded in individuals living in a malaria-endemic area. Journal of Immunology, 183(3), 2176–2182. 10.4049/jimmunol.0901297

Wood, S. N. (2011). Fast stable restricted maximum likelihood and marginal likelihood estimation of semiparametric generalized linear models. Journal of the Royal Statistical Society Series B, 73(1), 3–36. 10.1111/j.1467-9868.2010.00749.x

Yang, R., Avery, D. T., Jackson, K. J. L., et al. (2022). Human T-bet governs the generation of a distinct subset of CD11c^high^CD21^low^ B cells. Science Immunology, 7(73), eabq3277. 10.1126/sciimmunol.abq3277

Yang, S., Corbett, S. E., Koga, Y., et al. (2020). Decontamination of ambient RNA in single-cell RNA-seq with DecontX. Genome Biology, 21(1), 57. 10.1186/s13059-020-1950-6

Ye, J., Ma, N., Madden, T. L., et al. (2013). IgBLAST: An immunoglobulin variable domain sequence analysis tool. Nucleic Acids Research, 41(W1), W34–W40. 10.1093/nar/gkt382

Yeo, L., Lom, H., Juarez, M., et al. (2015). Expression of FcRL4 defines a pro-inflammatory, RANKL-producing B cell subset in rheumatoid arthritis. Annals of the Rheumatic Diseases, 74(5), 928–935. 10.1136/annrheumdis-2013-204116

Zumaquero, E., Stone, S. L., Scharer, C. D., et al. (2019). IFNγ induces epigenetic programming of human T-bethi B cells and promotes TLR7/8 and IL-21 induced differentiation. eLife, 8, e41641. 10.7554/eLife.41641

